# How graph cycles shape ecosystem stability

**DOI:** 10.64898/2026.12.22.775339

**Authors:** François Thibault, Maxime Clenet, Dominique Gravel, Antoine Allard

## Abstract

Ever since the works of Robert May, it has been understood that ecosystem stability is linked to the notion of complexity in the species’ interactions. However, it is still difficult to relate complexity to precise interaction structures. A possible advancement to characterizing the link between stability and interaction structure is in the feedback, which is known to play a major role in the behavior of dynamical systems. We propose a theoretical reinterpretation of stability through feedback, with a particular focus on how it is shaped by graph cycles. We then show, using 117 empirical network datasets, that the cycle strengths of food webs are limited, which limits feedback and favors stability. Finally, we use the graph cycles framework to decouple the influence of specific cycles, allowing us to estimate the stability of the empirical datasets with only a subset of the structure. This provides a theoretical correction to known proxies for stability, shows the dominance of 2- and 3-cycles in determining stability, and also shows that weak cycles longer than 3 species play a major role in fine-tuning the stability of ecosystems.

## I. INTRODUCTION

The foundational work of Robert May [1] sparked the complexity-stability debate [2, 3] in ecological theory, which opposed the theoretical idea that large and complex systems tend to be unstable to the empirical observation that complex ecosystems remain stable [4–6]. This contradiction has been shown to come from the simplicity of the theoretical models used, and has been reconciled in part through the introduction of targeted mechanisms such as trophic coherence [7], pairwise correlation [8], specific interaction types [9, 10], the presence of weak interactions [11, 12], population structures [13], adaptive [14, 15] and spatial [16] behaviours, indirect interactions [17, 18] and biologically-constrained structures [19]. However, many of these approaches are based on macroscopic properties of the interactions between species, and often lack the ability to integrate finer-tuned structures on a micro- or mesoscopic scale. Notably, in the study of food webs, there is still a difficulty in relating specific substructures of interactions to the stability of the whole system. Theoretical advancements on this matter would allow for a more empirical study of stability by identifying critical substructures for stability.

Promising approaches in this aspect are the study of graph motifs [20–23], which focuses on enumerating specific substructures, and loop analysis [24, 25], which studies the cycles in a system (i.e. paths of interactions that start from a species and return to the same species) and the feedback they generate. Through this latter approach, Neutel and collaborators have shown that the weak links in a system limit the strength of the destabilizing long cycles [11], and that 3-species cycles, or *3-cycles*, are directly correlated with stability [26–28]. In particular, Refs. [28, 29] show that the ratio of the combined strengths of the 3-cycles over the one of the 2-cycles is a good indicator of stability, hinting to the fact that short cycles play a determining role in shaping stability. This ratio has then been extended to the 2*k* +1/2*k*-cycles ratios [30].

These results showed that graph cycles play an important role in stability, although the specific mechanisms through which stability can emerge from them remains elusive. Our aim in this paper is to reinterpret stability through the following chain of effect: The cycles of a system are the building blocks of feedback; feedback determines the spectrum of the interaction matrix; and the spectrum determines stability. Importantly, we develop a numerical approach in which we decouple the contribution of specific cycle lengths to the feedback, and use this approach to determine which lengths matter in shaping stability.

We characterize the cycles, the feedback and the stability of 117 empirical food webs [5] and show that their structure limits cycle strengths. Then, using our approach to estimate feedback contributions and stability from a subset of the cycles of the food webs, we revisit the 2*k* + 1/2*k*-cycles ratios to show that there is actually little correlation with stability if we remove the influence of 2- and 3-cycles. Finally, we use our approach to estimate stability using only cycles of specific lengths, and reconfirm the dominance of 2- and 3-cycles in shaping stability. We further show that obtaining a fine-tuned estimation of stability is possible if we consider the right balance of cycles of intermediary length, but that longer cycles contain little information about stability. Altogether, our results show that frameworks taking cycles into account give an insightful view on how the structure of a network shapes its spectrum, and how the interactions in an ecosystem influence its stability.

## II. MATERIAL AND METHOD

### A. Linear stability analysis

We consider an ecosystem of *n* species with abundances **b** = {*b*_1_, *b*_2_, …, *b*_*n*_} that change according to the abundances of all species

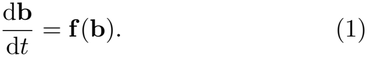

Assuming an equilibrium **b**^∗^ such that **f** (**b**^∗^) = 0, we introduce a small perturbation **x** on all abundances around equilibrium with **f** (**b**^∗^ + **x**). By linearizing the system, we find that the perturbations will change according to

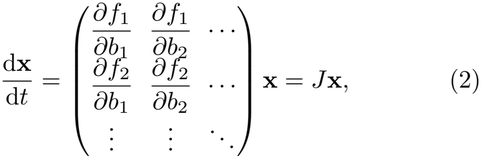

where *J* is the Jacobian matrix at the fixed point **b**^∗^, an *n* × *n* matrix that encapsulates the interactions around equilibrium between the *n* species of the ecosystem. Commonly referred to as the *community matrix* in ecological theory [31], its elements *J*_*ij*_ can be interpreted as the effect that a change of abundance in species *j* has on the abundance of species *i*.

A positive interaction *J*_*ij*_ > 0 means that species *i* benefits from *j*, while a negative interaction means that *j* inhibits *i*. Looking at pairwise interactions (*J*_*ij*_, *J*_*ji*_), we have that (−, +) interactions correspond to predator-prey interactions, while (−, −) or (+, +) are respectively competition and mutualism. A *J*_*ij*_ = 0 value means that species *j* has no effect on species *i*, and this can yield commensalist (0, +), amensalist (0, −) or nonexistant (0, 0) pairwise interactions.

In linear stability analysis, a system is said to be *stable* if the eigenvalues of *J* have only negative real parts [32]. This ensures that the solution of the perturbation will decay with time, ensuring a return to equilibrium. Otherwise, the perturbation would continue to grow, leading to a new state in the system that could involve the extinction of species.

Since *J* is not symmetric, its eigenvalues lie on the complex plane. Our main focus is on how interspecies interactions affect the spectrum, and we therefore consider Jacobians with null diagonals. This ensures that the spectrum is centered at the origin of the complex plane (0, 0). In this context, the real part of the rightmost eigenvalue *λ*_max_ indicates the amount of self-interactions needed to stabilize the system [5, 11], and can be considered to be the measure of *instability* in the system.

### B. Polynomial coefficient and simple cycles

The spectrum of any square matrix *J* is calculated from the characteristic polynomial det(*J* −*λI*) = 0 where *I* is the identity matrix. This equation yields a polynomial of degree *n* written as

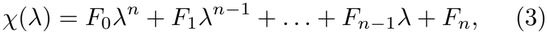

where *F*_*k*_ is known as the feedback of level *k*. The eigenvalues of *J* are the roots of Eq. (3), that is the values of *λ* such that *χ*(*λ*) = 0. The characteristic equation has often been studied qualitatively in theoretical ecology, usually with the convention of *F*_0_ = −1, which follows the general understanding that a positive feedback *F*_*k*_ > 0 enhances perturbations while a strong negative feedback *F*_*k*_ < 0 generates oscillatory dynamics [24]. Notably, the Routh-Hurwitz criteria give two qualitative conditions for stability (one requiring all feedbacks *F*_*i*_ to have the same signs, and one requiring higher-level feedback to be weaker than lower-level feedback), which have been used to qualitatively identify stable Jacobians [25, 33–35]. In this paper, we refer to the collection of *F*_*k*_ with *k* from 1 to *n* as the *feedback signature* of a system.

We study the characteristic polynomial through the loop analysis of Levins [24, 25]. First, we consider the signed, weighted and directed graph *G*(*J*), or simply *G*, that has *J* as its adjacency matrix. The vertices of *G* are the *n* species of the ecosystem, and the weight of the edge from vertex *j* to vertex *i* (noted *j* →*i*) is given by the element *J*_*ij*_. A *simple cycle* on this graph is a path that starts and finishes on the same vertex, while never visiting other vertices more than once. A *k*-cycle is a simple cycle of length *k*. A 1-cycle is a self-interaction corresponding to the diagonal *J*_*ii*_, a 2-cycle is a reciprocated pairwise interaction, a 3-cycle is a triangle *i* →*j* →*k* → *i* and so on. We say that two cycles are *disjoint* if they do not have any vertex in common. The term *feedback loop* is often used in the literature instead of *cycle*, and the two can be used interchangeably in this context [24, 28, 30].

We note *S*_*k*_ the set of all subgraphs of *G* formed of *k*-cycles or unions of disjoint cycles with a total of *k* vertices. The feedback *F*_*k*_ is calculated by summing on all subgraphs *S* ∈ S_*k*_,

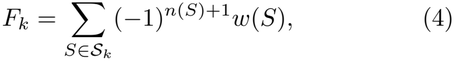

where *n*(*S*) is the number of disjoint cycles in *S*, and *w*(*S*) is the *strength* of *S*, given by the product of the weights along its edges. A subgraph with an even number of cycles will have an extra negative sign.

Figure 1a illustrates how a simple graph can be decomposed into cycles, and how feedback is calculated from them. In this particular example, the feedback of level 2, *F*_2_, is computed by summing the strengths of the three 2-cycles, and the feedback *F*_3_ is computed from the strength of the only 3-cycle. The feedback *F*_4_ is computed by summing the strength of the two 4-cycles and of the disjoint pairs of 2-cycles. Note that among the three 2-cycles, only one pair is disjoint, and this pair contributes negatively to *F*_4_ since there are two cycles. Similarly, *F*_5_ is computed from the positive contribution of the 5-cycle, and the negative contribution of a disjoint union of one 2-cycle and one 3-cycle. Finally, *F*_*k*_ = 0 for *k* > 5 since there are only 5 vertices.

**FIG. 1.**
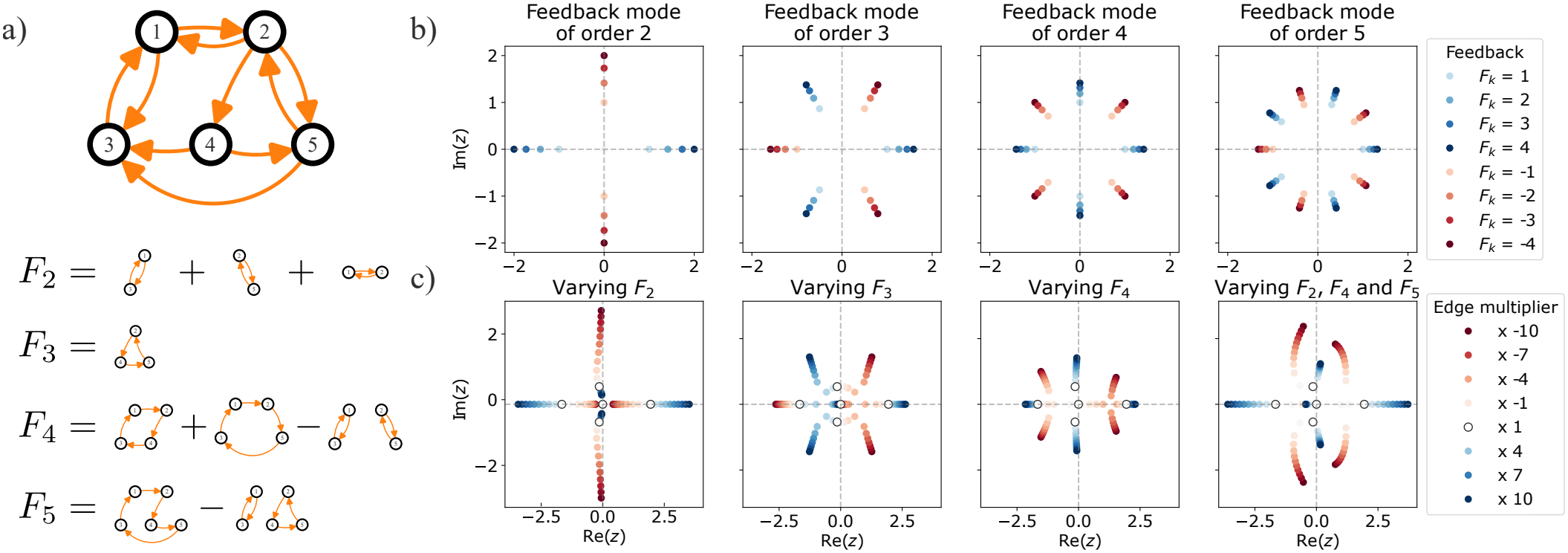
**a)** Illustration of the contributions of cycles to the ecosystem feedback in a small example of 5 species. The feedbacks of level 2 and 3, *F*_2_ and *F*_3_, are given by a sum over all 2- or 3-cycles. The feedbacks of level 4 and 5, *F*_4_ and *F*_5_, are a mixed contribution of, respectively, the 4-cycles and the pair of disjoint 2-cycles and the 5-cycle and pair of disjoint 2-cycle and 3-cycle. **b)** Along the row: Illustration of the feedback modes of order 2 to 5, for different feedback strengths. The red dots show the negative feedback modes, and the blue dots the positive modes. **c)** Spectrum of the example graph in a). The white dots show the spectrum when considering that every edge has weight 1. The colored dots show the spectrum when we add a multiplier on the edge weights of (2 → 1), (4 → 5), (4 → 3) and (1 → 2) respectively from left to right. Red dots correspond to a negative multiplier, while blue dots correspond to a positive multiplier.

Since the strength *w*(*S*) can be positive or negative, negative and positive cycles can cancel each other out in Eq. (4). For example, a graph composed only of a negative 3-cycle of strength −1 and a positive 3-cycle of strength +1 will have no feedback of level 3, i.e. *F*_3_ = 0. In the same way, combinations of smaller cycles can cancel larger cycles. For example, in a combination of 2 positive 2-cycles, we would have (−1)^*n*(*S*)+1^ = − 1 and thus a negative contribution to *F*_4_, which would cancel the contribution of a positive 4-cycle of the same strength.

### C. How cycles shape the spectrum and stability

To get a better understanding of the interplay between feedback and stability, we focus on a simpler case with only one level of feedback and whose characteristic polynomial is

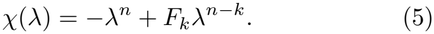

There are *n* − *k* zero eigenvalue (*λ* = 0) and *k* nonzero eigenvalues uniformly distributed around a circle of radius 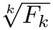, with an orientation determined by the sign of *F*_*k*_. We refer to these eigenvalues as the *feedback mode* of order *k*, of which Fig. 1b provides an illustration.

While feedback modes are the solutions to an unrealistic, special case, they remain useful in illustrating the resulting eigenvalues for a matrix with a particularly strong feedback at level *k* that will push its spectrum towards the eigenvalues *λ*^*k*^ = *F*_*k*_. Reference [36] demonstrated a similar behavior through the hypotrochoidal law for random matrices with enforced cycles of length *k*.

Figure 1c illustrates this intuition using the example in Fig. 1a. We consider that the original network has original edge weights equal to 1, then we choose a specific edge and multiply its strength by a chosen value. Then, we compare the spectrum of the original network to the spectrum with the edge multiplier. The first example is done with a multiplier on edge 2 →1. Edge 2 →1 only appears in the feedback *F*_2_, and so we expect it to only affect the feedback mode of order 2. This is what we observe on the left panel of Fig.1c): as the strength of the multiplier is increased, the spectrum moves more and more towards either the positive or the negative feedback mode of order 2. The next panel shows a similar behavior with edge 4 → 5, which only affects feedback *F*_3_ since its contribution to feedback *F*_5_ cancels itself (through the 5-cycle and the combination of one 2-cycle and one 3-cycle). In this case, the spectrum moves toward the feedback modes of order 3. The same experiment is made with edge 4 → 3 (feedback mode of order 4), then with edge 1 → 2. In the latter case, feedbacks *F*_2_, *F*_4_ and *F*_5_ are all affected by the strength modification. We observe that the spectrum moves according to the three feedback modes, but with a tendency for the mode of order 2 to take over as the multiplier increases. This happens because the mode of order 2, which scales in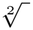, is stronger than the modes of order 4 and 5 (which scale in 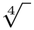 and 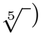).

In summary, the cycles of a Jacobian determine the feedbacks *F*_*k*_ of the system, which push the eigenvalues along feedback modes and therefore affect instability *λ*_max_. Thus, negative 2-cycles (predator-prey relations), which affect the only mode that does not push eigenvalues along the real axis, will have an important role in stability.

Since the eigenvalues are pushed to a circle of radius 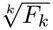, there is a decay in 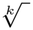 that needs to be overcome with increasing values of *k*, meaning that lower feedbacks can contribute more to the shape of the spectrum. We observe that this difference in scaling is often counterbalanced by the extremely large number of disjoint unions of small cycles who contribute to higher level feedbacks. To properly study the contribution of specific feedbacks to the spectrum, we will often consider the *rescaled feedback* of a network, which corresponds to the 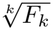 values.

A notable example of the feedback mode representation is in the reinterpretation of the elliptical law guided by the pairwise correlation coefficient 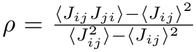 where ⟨·⟩ denotes the mean across all off-diagonal elements [8, 9]. A positive *ρ* shows a tendency for off-diagonal pairs *J*_*ij*_ and *J*_*ji*_ of the Jacobian to have the same sign, either in competitive (−,−) or mutualistic (+, +) interactions, while a negative *ρ* shows that the off-diagonal pairs tend to have a different sign, in predator-prey (−, +) interactions. The spectrum of a random Jacobians is represented by an ellipse, which spreads out along the real axis if *ρ* is positive, or along the imaginary axis if it is negative. These situations can be reinterpreted through the feedback modes: Jacobians with many (+, −) interactions have many negative 2-cycles, thus *F*_2_ < 0, and they will tend towards the negative mode of order 2 which spreads along the imaginary axis. Jacobians with strong (+, +) or (−, −) interactions will have many positive 2-cycles, thus *F*_2_ > 0, and their spectrum will spread along the positive mode of order 2 (the real axis).

### D. EMPIRICAL food webs

We base our study on 117 empirical food webs obtained from Jacquet *et al*. [5]. The Jacobians of these food webs were obtained from biomass, consumption, production and diet datasets which were set to equilibrium through the Ecopath model. We note that some species with similar physiological attributes were aggregated into the same trophic species. More details on specific graphs can be found in Supp. Section X, and we refer to the original paper for more specifics on how the Jacobians were modeled.

## III. RESULTS

Figure 2 shows the feedback signature of the Caribbean trophic network [37] (food web 12 in the Supp. Table), as well as the total strengths of its *k*-cycles up to length 14. We first notice an alternation in negative and positive feedback across levels, such that even feedbacks are negative and odd feedbacks positive. This alternation is not the due to an alternation in the sign of the total strength of *k*-cycles [as seen in (the red dots of) Fig. 2], but instead due to the intricate contribution of the disjoint smaller, cycles.

**FIG. 2.**
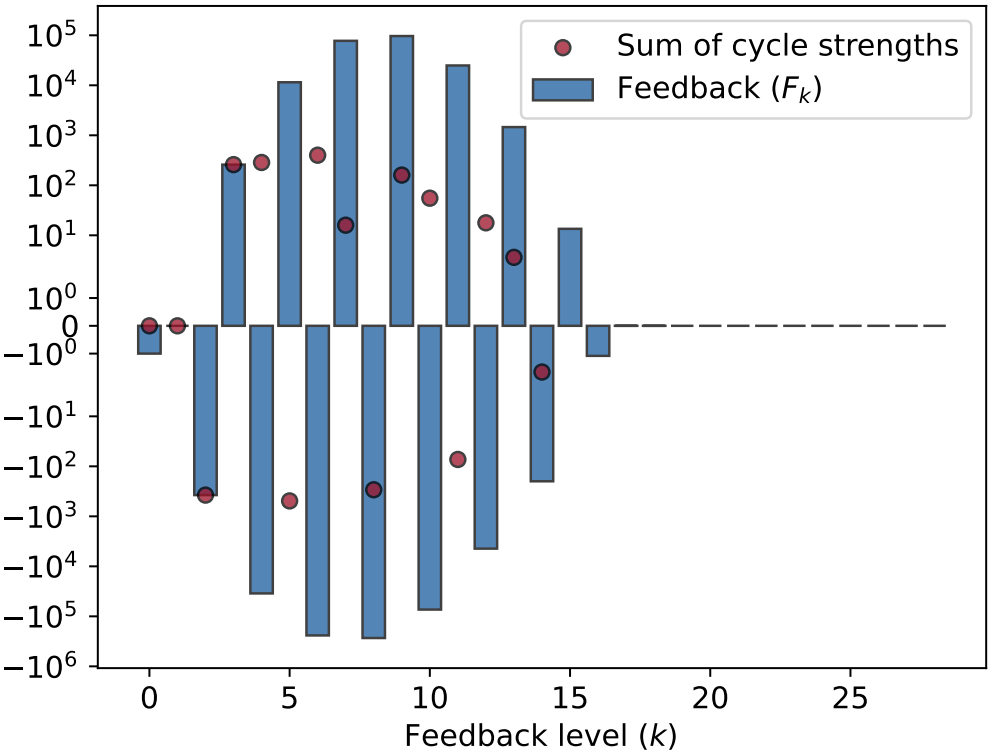
In blue, the feedback signature of the Caribbean trophic network (*n* = 28) [37]. In red, the sum of the cycle strengths of *k*-cycles up to *k* = 14. The black dotted line corresponds to the value 0, and strength values are shown in a log scale.

Similar alternating patterns had already been reported by Ref. [30], but the graph cycle framework now provides an explanation: it is a result of the predominant influence of disjoint combinations of negative 2-cycles and positive 3-cycles. Indeed, we observe from Eq. (4) that negative 2-cycles and their combinations contribute negatively to all even feedback (*F*_4_, *F*_6_, …), and that positive 3-cycles contribute positively to odd levels of feedback through their disjoint combinations with 2-cycles. Therefore, alternating patterns are a characteristic of systems with a strong negative *F*_2_ and strong positive *F*_3_. Supplementary Section I shows that this alternation is a general trend in all our empirical networks, and thus that all food webs tend to have many negative 2-cycles, many positive 3-cycles, and disjoint combinations of 2- and 3-cycles strong enough to overshadow the feedback contribution of longer cycles.

Figure 2 also shows how different feedback and total cycle strength can be, thereby highlighting the importance of the contribution of disjoint combinations of smaller cycles.

### A. Empirical networks have weaker feedback than randomized networks

Drawing inpiration from the study of qualitative stability on gene regulatory networks [38], we now compare the distribution of cycle strengths and the feedback signature of the empirical trophic networks to ensembles of randomized networks. We use two different randomization algorithms, which are detailed in Supp. Sec. II. In total, different implementations of the shuffling algorithms yield five randomized network ensembles, which can be summarized as (1) random shuffling of the matrix entries, and random swapping of edges (2) preserving row weights, (3) preserving column weights, (4) alternating between row or column weights preservation and (5) mixing row and column weights.

Figure 3a compares the total strength of cycles of the Caribbean food web with that of the randomized networks. We observe that the Caribbean food web has weaker cycles than expected if species were to interact randomly. This is true for all cycle lengths and signs, except for the negative 2-cycles and positive 3-cycles who are stronger than in the random networks. As a consequence of the weaker cycles, we observe in Fig. 3b that the feedback of the randomized networks is generally stronger than the one of the Caribbean food web. This increased feedback translates into a higher instability *λ*_max_ for randomized networks, as observed in Fig. 3c.

**FIG. 3.**
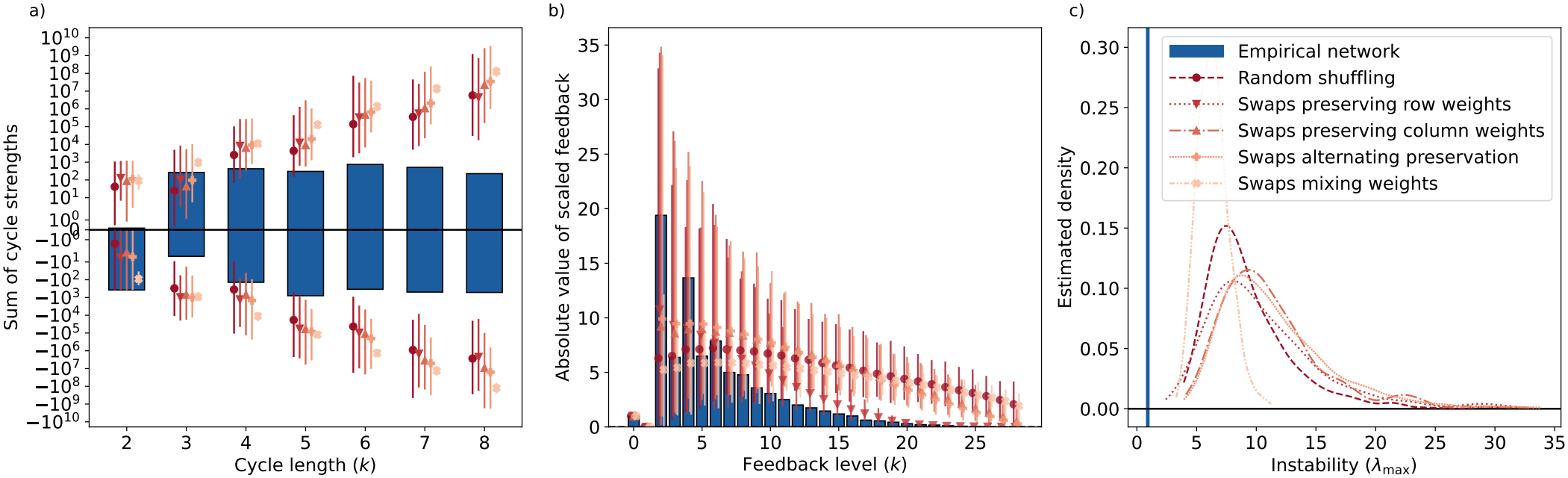
a) In blue, sums of the *k*-cycle strengths in the Caribbean food web, separated by negative and positive cycles. In variations of red, the median of cycle strength sums in a sample of 1000 networks from the five different randomization models. Each network of the MCMCs is separated by 10000 swaps. Error bars show the minimal and maximal value of the sample. b) In blue, absolute value of the rescaled feedback of the Caribbean food web. In variations of red, median, minimal and maximal value of the randomized networks. c) In blue, instability *λ*_max_ of the Caribbean food web. In variations of red, kernel density estimators of the instability distribution for the randomized networks. The curves cut exactly at the minimal and maximal value of the distribution.

While Fig. 3 shows the results for only one network, weaker cycles, weaker feedback and higher stability are oberved across all 117 empirical networks, as shown in Supp. Sec. III. We also confirm that the empirical networks have stronger negative 2-cycles and stronger positive 3-cycles than expected in random networks. In Supp. Sec. IV, we test the effect of structure, weights and signs on the cycle sums, the feedback and on instability. This is done by comparing unweighted and/or unsigned versions of the food webs to their randomized counterparts. Our results show that weak feedback is not caused by the presence or absence of cycles, but rather by how the edge weights are distributed in them. These results also highlight the important role of the signs of the cycles to determine stability, and show that the signs in the empirical food webs are distributed to make systems more stable than expected with random interactions.

In their work on gene regulatory networks, Albergante et al. [38] show that the absence of feedback loops in their system leads to a structure in which a vertex that has a high out-degree is expected to have a low in-degree, and vice-versa. This comes from the idea that to be in a feedback loop, a vertex needs to have both an incoming and an outgoing edge, and thus a vertex that has a high number of incoming edges is more likely to create a feedback loop if it also has a high number of outgoing edges, and vice-versa. For weighted ecological systems, this translates as expecting a species that exerts a high ecological pressure (through predation, mutualism, etc.) to receive little pressure, and inversely for a species that exerts a low pressure to receive a high pressure.

From a network viewpoint, we interpret this condition as a bound on the product of total weighted in-degrees and total weighted out-degrees of a vertex. With this, a species with an especially high in-degree would be expected to have an especially low out-degree, while a species with a moderate in-degree could have a moderate out-degree. From a Jacobian matrix viewpoint, we count the total pressure that a species *j* exerts on the system as the row sum 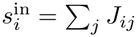, and the total pressure that it receives as the column sum 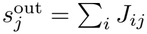, and the condition corresponds to a bound on the product 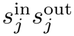 for every *j*.

Figure 4 shows a scatter plot of the row sums vs. column sums for every species in the 117 ecosystems. To facilitate comparison across ecosystems, absolute values of all strengths were considered, and all Jacobians were normalized by the strongest interaction strength. In Fig. 4, we observe a tendency for species to have a low row/column sum product, with a total of 66.2% of the species having a product lower than 0.005. This proportion of species with a low product is higher than expected by chance, as we observe when comparing to the randomized networks (see Supp. Sec. V). Thus, we observe that food webs are organized in such a way that very few species will exert a high predation pressure and have high prey pressure at the same time. This is a structural feature that explains, in part, the mechanism that allows a lower feedback in empirical foodwebs.

**FIG. 4.**
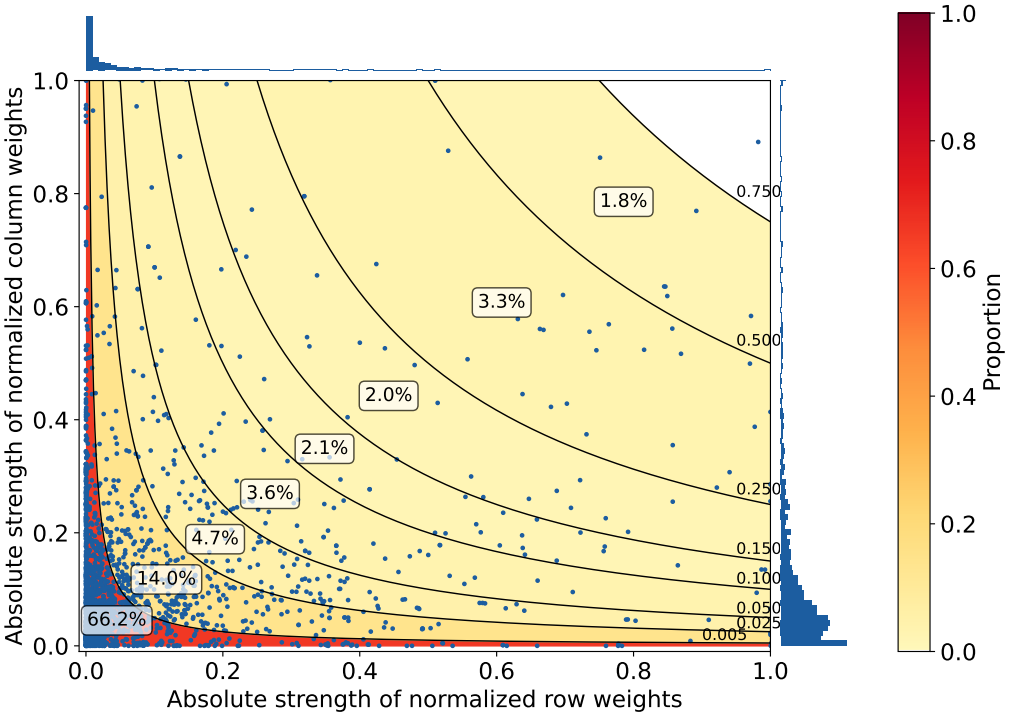
Scatter plot of the total sum of absolute weights of the outgoing edges and of the incoming edges of the species in the 117 food web dataset. The black curves show the isoclines *xy* = factor where the factor is written in black to the right of the curve. The text in white boxes and the colormap indicate the proportion of species who lie in a given region between two isoclines. The histograms on the top and the right of the figure show respectively the distribution of strengths (absolute and normalized) for the in-degrees and the out-degrees.

### B. The 3/2-cycle ratio does not generalize to the 2*k* + 1/2*k*-cycle ratio

We now revisit the feedback ratio vs. pairwise correlation debate [28–30, 39] using our larger dataset. Figure 5a confirms that there is a positive correlation between the ratio 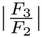 and instability *λ*_max_ in our empirical dataset, as observed in Refs. [28–30].

**FIG. 5.**
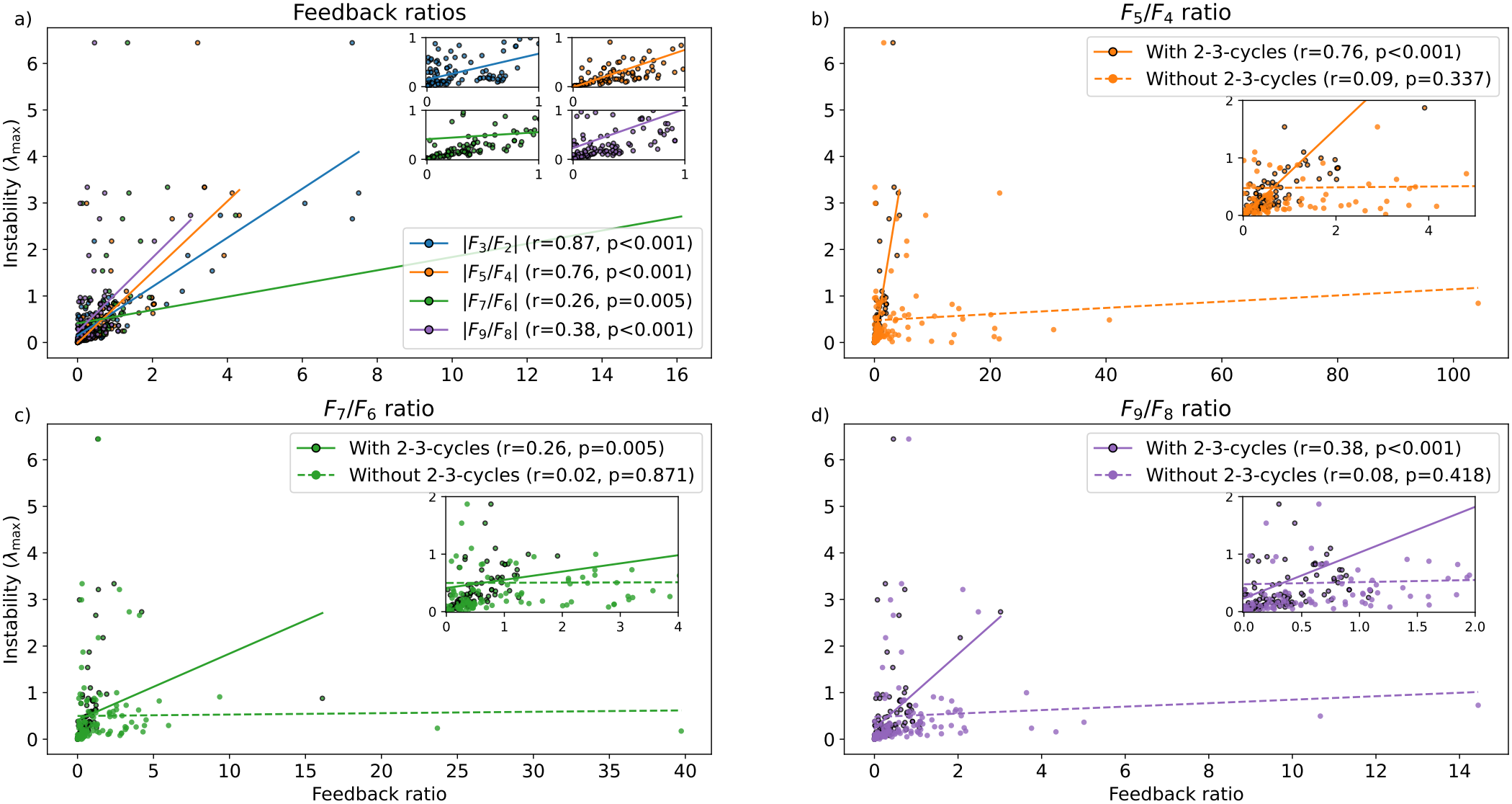
a) Scatter plot of feedback ratios 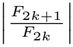 against the instability *λ*_max_ in the 117 foodwebs. The lines correspond to a linear fit, with Pearson correlation coefficient and p-value written in the legend. b) c) & d) The same feedback ratios 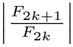, compared to the ratios 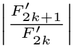 calculated from removing the influence of disjoint combinations of 2- and 3-cycles to the feedback. Linear fit and pearson correlation coefficients are also shown in the legend. In all subplots, insets show details in the lower values of the 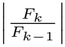 ratios.

The ratio 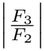has been generalized by Ref. [30], who showed that ratios 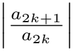, with *a*_*k*_ = Tr(*J*^*k*^) being the trace of the *k*-th power of the Jacobian matrix, are also positively correlated with stability. The diagonal of the *k*-th power of matrix *J* gives all the walks that go from vertex *i* itself, including those with repeated vertices and edges, effectively counting all the *k*-cycles and the unions of *joint* smaller cycles. The trace of the power *J*^*k*^ thus gives a complementary information to the feedback, and is used as a proxy for feedback in the study of Feng and collaborators.

We confirm in Fig. 5a that the generalized correlations stand when we use the values of feedback instead of the trace of powers. However, we subsequently show in Figs. 5b–d that these correlations are predominantly the result of the combinations of disjoint 2- and 3-cycles, and are therefore not an effect of longer cycles. This result is obtained by separating the feedback contribution of the combinations of the disjoint 2- and 3-cycles from the feedback contribution of the longer cycles: The terms of Eq. (4) are separated into terms using only 2- or 3-cycles and terms containing cycles of length 4 or more, respectively yielding a feedback signature 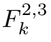 and 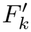 such that 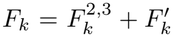. The feedback signature 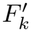, which corresponds to the feedback without the contribution of the disjoint combinations of 2- and 3-cycles, are then used to calculate the generalized feedback ratios 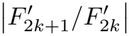, which is shown to correlate only poorly with stability in Figs. 5b–d.

This result shows that the correlation of the generalized ratio 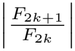 with instability, which could mistakenly be attributed to longer cycles, is predominantly a result of the 2- and 3-cycles in the graphs. This means that the contribution of combinations of disjoint unions of 2- and 3-cycles, which scales in a combinatorial way, will make most longer cycle contributions negligible and will be the main driver of the feedback ratios at all levels.

### C. Estimating stability from small cycles

The positive correlation between the ratio 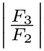 and instability *λ*_max_ observed in Fig. 5a is in direct contrast to the absence of correlation with both pairwise correlation and level 2 feedback that is shown in Supp. Sec. VI. The absence of correlation between pairwise correlation and level 2 feedback is expected from theory: These measures give information on the feedback mode of level 2, which is always negative in our dataset of foodwebs. Thus, these measures are more related to the spread of the eigenvalues on the imaginary axis than to the spread on the real axis. Additional information can still be used to estimate stability, notably through the bulk of the elliptical law which is driven by the mean, the variance, and the pairwise correlation of the interaction strengths [8]. However, this approach, being developed for random matrices, is limited when it comes to the evaluation of stability in empirical matrices (see Supp. Sec. VII).

Adding the feedback of level 3 adds a new dimension to reproduce the spectrum through the feedback mode of order 3. Since it is often the strongest mode after the one of order 2, this brings back an essential information about the spread along the real axis. Hence, the Neutel ratio [29], based on the feedbacks of level 2 and 3, is more reliable to estimate stability in our dataset (see Fig. 6a for the estimation on part of the dataset, and Supp. Sec. VII for the estimation on all networks).

**FIG. 6.**
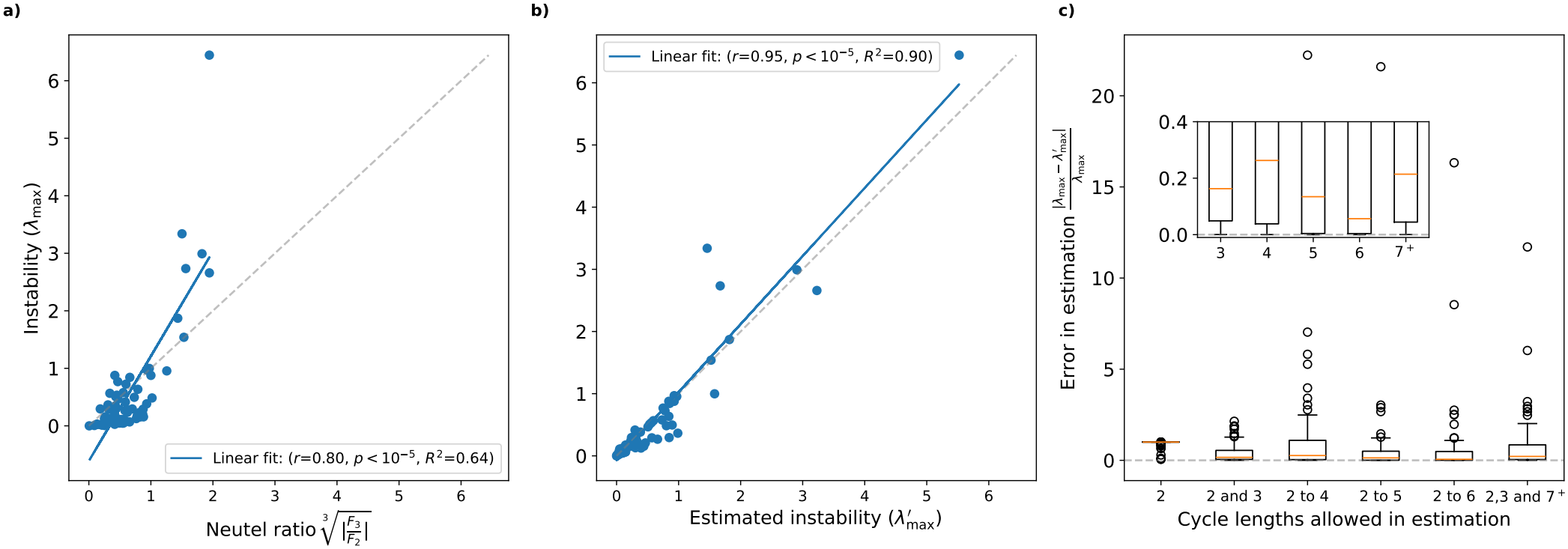
**a)** Scatter plot of the Neutel ratio [28] against the empirical instability for the small networks (*n* ≤ 25). The gray line represents *y* = *x*, while the blue line shows a linear fit on the points. Pearson coefficient *r*, p-value *p* and mean squared error *R*^2^ are shown in the legend of the figure. **b)** Estimation of instability when adding the disjoint combinations of the 2- and 3-cycles, shown against empirical instability. **c)** Box plot of the relative error in instability estimation when considering the contribution of cycles of specific lengths. Respectively, the estimation uses the contribution of 2-cycles, 2- and 3-cycles, 2- to 4-cycles, 2- to 5-cycles, 2- to 6-cycles, and excludes 4-, 5- and 6-cycles. The inset box shows a close up of the boxes. Gray line shows *y* = 0. Graph 113 was excluded from the analysis for the sensitivity of the estimation error caused by its almost zero instability of *λ*_max_ < 10^−16^.

We show here that it is possible to improve the estimation obtained from the Neutel ratio if we consider the unions of disjoint cycles. Calculating the specific influence 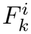 of the *i*-cycles, as was done in the analysis of Fig. 5, can be done using any targeted cycles in a trophic network: By filtering the terms of Eq. (4) to keep only those that contain targeted cycles, we obtain the feedback signature 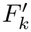 that corresponds to the feedback generated only by these specific cycles. This feedback signature 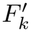 is then used as an estimate of the characteristic polynomial through Eq. (3), from which an estimated spectrum and estimated instability are extracted.

We use this method to estimate instability *λ*_max_ using cycles of selected lengths. We start by estimating the contribution of the 2-cycles, thus the feedback signature 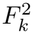 and its corresponding instability. Knowing that the 2-cycles are negative in our dataset and therefore act little on the spread of the spectrum along the imaginary axis, we expect this to yield a poor estimation. We therefore allow additional cycle lengths, adding iteratively 3-cycles, then 4-cycles and so on up to 6-cycles to obtain more complete estimates of instability. That is, we estimate instability 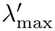 using the feedback signatures 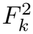, then 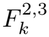, 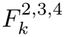, 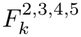 and 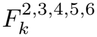. Using this approach, we quantify the exact contribution that 2-cycles, then 2- and 3-cycles, and so on, have on the stability of the system.

The enumeration of cycles and the enumeration of disjoint unions of cycles grows combinatorially with the number of vertices in a network, which quickly makes this calculation intractable for anything else than small networks. Supp. Sec. VIII shows how the number of operations can be divided by a combinatorial factor to considerably reduce the computation time required to calculate the exact contributions for the targeted cycles, which allows to make the analysis for foodwebs up to 25 species. This yields a characterization of cycle influence in 82 networks from our dataset of 117 networks.

Figures 6a–b show that estimating the spectrum while allowing only cycles of length 2 and 3 recovers an important portion of stability in the foodwebs, which was initially missed with the Neutel ratio that does not consider feedbacks of higher levels. For most studied networks we observe a good approximation of *λ*_max_ using only 2- and 3-cycles, with an error of less than 20% for more than half of our networks. This reinforces the intuition behind the Neutel ratio [28], showing that considering disjoint combinations of cycles further increases the estimation.

Figure 6c shows that the estimation becomes more accurate when allowing for longer cycles. Note that the estimation’s error does not decrease monotonically when increasing the allowed cycle lengths, since the addition of 4-cycles initially worsens the estimation, which is then corrected with the addition of 5-cycles and 6-cycles. This non-monotonic behavior is also observed in the estimation for one specific graph at a time, as we show in Supp. Sec. IX. The right balance between cycles of longer length is therefore necessary when fine-tuning the estimation of stability.

Long cycles have been theorized to be destabilizing, and Neutel *et al*.’s work has shown that their tendency to be weaker than short cycles may contribute to the stability of food webs [11]. We test if weak long cycles contain relevant information about stability by estimating the rightmost eigenvalue using cycles of length 2, 3, and 7 or higher. In other words, stability is estimated while excluding the 4-, 5- and 6-cycles in the calculation. The rightmost box of Fig. 6c shows that the estimation using 2-, 3- and 7- and higher cycles is not better than when using only 2- and 3-cycles. This result shows that the long cycles have a limited influence on stability, and that a good proxy for stability should principally focus on the balance of cycles of short and intermediary lengths.

## IV. DISCUSSION

We investigated how cycle structures shape the stability of ecosystems through three complementary analyses: A first one showing that empirical food webs have weaker cycles than expected, a second one showing that feedback ratios are dominated by the contributions of 2- and 3-cycles, and a third one where we estimate the stability of the food webs from their cycles of selected lengths.

Our results on the feedback of empirical food webs shows that empirical systems avoid configurations that yield strong cycles and strong feedback, resulting in more stability. These results are in concordance with theoretical models in the literature according to which weak interactions can dampen oscillations [40], increase local stability [41], accelerate return to equilibrium [42] and increase species’ survival rate [43]. We have additionally shown that the decreased cycle strength is related to the asymmetry between exerted and received pressure in species, which has been observed in empirical food webs to be caused by the asymmetric body-size ratios in predator-prey interactions [4, 6, 44], by a competitor hierarchy in competitive interactions [45], or in general by structural dependencies in specie’s traits [46]. Our results join these findings by providing a theoretical link on how the effect of species’ traits on the structure of food webs will affect their stability.

Our careful consideration of Eq. (4) allowed us to decouple the contribution of specific cycles to the feedback of a chosen level *k*. We used this approach to decouple the feedback contribution of the 2- and 3-cycles and the feedbacks of higher levels, and found that the observed correlation between stability and the feedback ratios 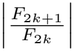disappears when the contribution of the 2- and 3-cycles is removed [30]. This shows that this correlation is a result of the contribution of 2- and 3-cycles, and further shows that these small cycles dominate all levels of feedback in empirical food webs.

Finally, we proposed a new approach, based on the decoupling of the specific contribution of cycles, to estimate stability through cycle analysis. We believe that our method of estimating stability from an estimated characteristic polynomial solves conceptual problems that were addressed about Neutel’s ratio [39]. Notably, since our approach uses the roots of a characteristic polynomial, the value of instability we obtain is directly comparable (i.e. comparing values with the same units) to the empirical value. Furthermore, our method of evaluating stability from these short cycles also considers higher order feedbacks, and we believe that this could provide a correction to the poor scaling observed in the Neutel ratio when used on systems with an increasing number of species.

Our results confirmed that the stability of empirical food webs can be estimated through the use of 2- and 3-cycles, and thus that these structures play a dominant role in ecosystem dynamics. Further investigation showed that intermediary cycles play a fine-tuning role that cannot be ignored however, and that a good estimation of stability requires a careful balance of cycles of many lengths. Finally, our results show that weak long loops do not help in estimating stability, confirming that it is the absence of strong long loops, more than the presence of weak long cycles, that favor stability [11].

Our research about cycles joins the research about motifs in ecological networks [20–23]. Notably, our framework gives the guidelines on how some motifs, for example made of positive 3-cycles, are less stabilizing and therefore less present than other motifs who would contain only negative 2-cycles [22]. The cycle analysis approach also shows how different motifs interact with each other, and could help in quantifying their global impact in a trophic network. Most importantly, our results show that, more than the presence or absence of cycles, it is the distribution of signs and weights among them that determines stability. This has direct implications for the study of motifs and shows that their signs and their weights can significantly change their effect on the dynamics.

Our approach shows the benefits of observing the cycles in an ecosystem and thus opens the door to new modeling strategies focused on identifying the most influential cycles in ecosystems [47–53]. In this sense, we also believe that the study of stability would gain from randomized ensembles of networks with specific cycle structures [54].

From an ecological perspective, it is known that many cycles form from omnivory and from species with a staged life cycle [13, 55–57]. Notably, in the fisheries that form an important part of our dataset, cycles can form from adults preying on juvenile fish, creating feedback that can have a strong impact on the dynamics and stability. We refer to a review by Gallien that points to more ways on how feedback loops can emerge in ecosystems [58].

One major limitation of our approach is the need for complete and robust datasets. Notably, there is no consensus about how to measure large ecological datasets and how to model interactions to obtain dynamical systems and Jacobian matrices from them. Considering the modeling difficulties faced when working with empirical ecological datasets, we stress that our study aims to develop a framework for the effect of cycles and feedback on stability rather than make scientific conclusions about the specific ecosystems used. We note the works of Cunico *et al*. [59], Li *et al*. [60] and Rota *et al*. [61] which show how loop analysis can be used to obtain conclusions about specific ecosystems.

Another important limitation is the computing time required for counting all the combinations of disjoint cycles. While the algorithm was pushed for food webs of up to 25 species, using an exact counting framework becomes unrealistic for larger or denser food webs. As such, while our approach is extremely informative for small food webs, there would be a need to implement faster methods to estimate the cycle contributions to confirm our findings in larger food webs [62].

While we have omitted the presence of self-interactions (1-cycles) in our study, we want to note that the loop analysis framework can also consider diagonal entries in the Jacobian matrices. These self-interactions are known to have an important effect on stability [63, 64], but we have chosen to omit this analysis in the current study to focus on the effect of the interspecies interactions. The inclusion of self-interactions through loop analysis is a challenge in its own right, notably because the diagonal interactions affect the center of the eigenvalue distribution rather than only its shape.

Our study is limited to the reinterpretation of local stability analysis through cycles and feedback loops. This assumes the existence of an equilibrium in the ecosystems, and does not consider the possibility of more complex dynamical behaviors such as oscillations and chaos. We refer to the work of Lever *et al*., for more details on how feedback loops can generate more complex dynamical behaviors [65]. In the same way, we note earlier works that reinterpret other resilience measures such as feasibility [66] or reactivity [67] through simple substructures of networks.

We revised and reinterpreted the loop analysis of Levins [24, 25], showing that its rigorous application unveils new information about ecosystems. While we focused on the feedback in trophic interactions, feedback is ubiquitous in ecological systems and recent works have aimed at characterizing its effect on multiple scales of organization in ecology [68**?**, 69]. As a matter of fact, feedback analysis is general and can be applied on many complex dynamical system, and it has notably been shown that feedback loops can unveil the behavior of small ecological models [70], planetary climate models [71], Turing processes [72] and gene regulatory networks [38]. We believe that our framework decoupling the contribution of individual cycles is one of the keys in understanding and quantifying the effect of feedback on the dynamics of complex systems.

## ACKNOWLEDGMENTS

This work was supported by Conseil de recherches en sciences naturelles et en génie du Canada and the Sentinelle Nord initiative from the Apogée Canada. We acknowledge Calcul Québec and Alliance de recherche numérique du Canada for their technical support and computing infrastructures.

## Notes

### Competing Interest Statement

The authors have declared no competing interest.

