## Supplemental Material for "How graph cycles shape ecosystem stability"

### Graph cycles shape ecosystem stability
### — Supplementary information —


François Thibault,[1,2,*] Maxime Clenet,[3] Dominique Gravel,[4] and Antoine Allard[1,2,†]

[1] *Département de physique, de génie physique et d'optique, Université Laval, Québec (Qc), Canada*

[2] *Centre interdisciplinaire en modélisation mathématique de l'Université Laval, Québec (Qc), Canada*

[3] *Centre d'Écologie Fonctionnelle et Évolutive, Université de Montpellier, CNRS, Montpellier, France*

[4] *Département de biologie, Université de Sherbrooke, Sherbrooke (Québec), Canada, J1K 2R1*


#### CONTENTS



| | | |
|---|---|---|
| I. | Sign alternation in the feedback signatures of empirical networks | 2 |
| II. | Algorithms for network randomization | 3 |
| III. | Comparison of feedback in empirical networks and in their randomized ensembles | 6 |
| IV. | Cycle sums, feedback and instability in unsigned and unweighted networks | 8 |
| V. | Comparison of in-out-degree product with randomized ensembles | 11 |
| VI. | No correlation between instability, pairwise correlation and feedback of order 2 | 12 |
| VII. | Estimating stability from pairwise correlation and Neutel ratio | 13 |
| VIII. | Faster calculation of disjoint cycle contributions to feedback | 15 |
| | 1. Replacing cycles with nodesets | 15 |
| | 2. Calculating the nodeset weigths | 15 |
| | 3. Enumerating disjoint nodesets and their strengths | 17 |
| IX. | Error in stability estimation does not decrease monotonically | 18 |
| X. | Metadata on empirical networks | 20 |
| | References | 23 |




[*] francois.thibault.8@ulaval.ca

[†] antoine.allard@phy.ulaval.ca

### I. SIGN ALTERNATION IN THE FEEDBACK SIGNATURES OF EMPIRICAL NETWORKS

The feedback signature $F_k$ of a jacobian has values that scale exponentially with the number of species $n$. To facilitate comparison between the different orders $k$, we consider instead the strength of the feedback modes. That is, we scale all feedbacks $F_k$ by taking its $k$-th root, and analyze the rescaled feedback $\sqrt[k]{F_k}$. In this section, to facilitate comparison across datasets, we normalize the rescaled feedback by dividing by the absolute value of the strongest $\sqrt[k]{F_k}$ (which is usually $\sqrt{F_2}$).

Fig. S1a) shows the normalized rescaled feedback of all jacobians in our dataset. We notice a strong tendency for systems to have a negative feedback of even order and a positive feedback of odd order. This alternation of sign is not strict, and some networks do exhibit an exception at intermediate or high values of $k$. The tendency towards alternation in sign is further demonstrated in Fig. S1b), where we count, for each network, the fraction of positive and negative values with odd or even feedbacks.

By confirming the alternation pattern in all networks, we also confirm that all networks tend to have strong negative 2-cycles, strong positive 3-cycles, and that the disjoint combinations of 2- and 3-cycles are often strong enough to overshadow the feedback contribution of longer cycles.

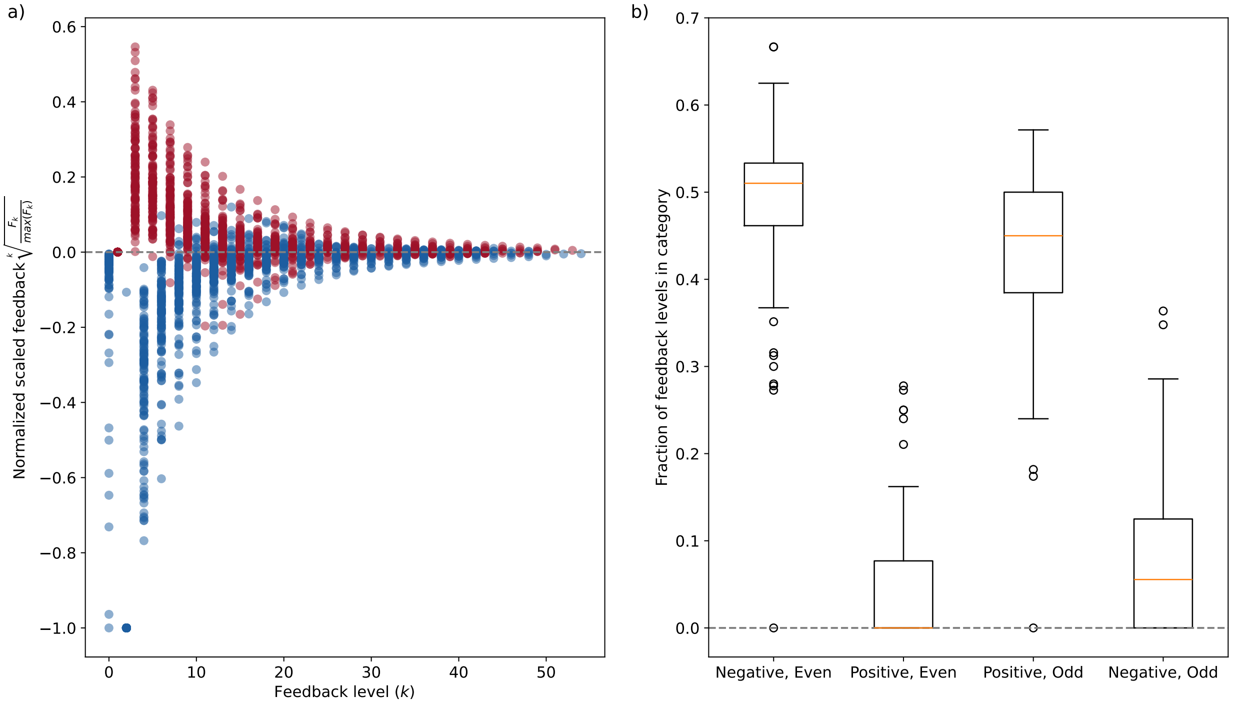


Fig. S1: a) Scatter plot of the normalized and rescaled feedback of the networks against their level $k$. In red, the feedbacks of even order and in blue, the feedbacks of odd order. b) Fraction of feedback values for each of the following categories respectively : Feedbacks of even levels $k$ that are negative, feedbacks of even levels that are nonnegative, feedbacks of odd levels that are positive, and feedbacks of odd level that are nonpositive. The fractions are obtained by dividing the total count for one individual network by the number of species $n$. In both figures, the gray horizontal line shows the y=0 line.

#### II. ALGORITHMS FOR NETWORK RANDOMIZATION

We use two shuffling algorithms, which yield a chosen number of randomized versions of the original network.

The first algorithm reshuffles all non-diagonal matrix entries uniformly at random. Sampling multiple networks using this algorithm gives an ensemble of networks with absolutely no structural correlation, while preserving the number of species, the connectance and the interaction strengths. Such an ensemble is reminiscent of the random matrices of May [51], albeit with a fixed interaction strength distribution. More specifically, we pick all values $A_{ij}$ from the initial matrix $A$ and re-assign them a unique position such that $A'_{k\ell} = A_{ij}$ in the new matrix $A'$. Since this re-assignment is made uniformly at random, there is no structural correlation. Since we keep all the values of the original matrix, the distribution of the interaction strengths is exactly the same as in the initial matrix $A$.

The second algorithm is a Markov Chain Monte Carlo (MCMC) algorithm shuffling networks with double edge swaps. Starting from the original network, two random edges $(j \to i);(\ell \to k)$ are picked and replaced with edges $(j \to k);(\ell \to i)$. This edge swap operation preserves the topological degree sequence, that is the number of neighbors for every species, and repeating it thousands of time gives a new network where each species has the same number of neighbors as in the original network. There are many ways to implement edge swapping algorithms for weighted and directed networks, and they all yield a different ensemble. We choose four different ensembles which use : 1) Swaps preserving row weights, 2) swaps preserving column weights, 3) swaps alternating between row or column weights preservation and 4) swaps mixing weights.

The double edge swaps are applied to the original network using the following scheme:

1. Start from matrix $A$.
2. Pick two edges $(j \to i)$ and $(\ell \to k)$ uniformly at random. In other words, pick two matrix entries such that $A_{ij} \neq 0$ and $A_{k\ell} \neq 0$.
3. Verify that $(\ell \to i)$ and $(j \to k)$ do not already exist. That is, verify that $A_{i\ell} = A_{kj} = 0$.
4. Verify that $(\ell \to i)$ and $(j \to k)$ are not self-loop. That is, verify that $\ell \neq i$ and $j \neq k$.
5. Make the swap. That is, $(j \to i);(\ell \to k)$ becomes $(\ell \to i);(j \to k)$. Details regarding the weights of the new edges vary depending on the chosen strategy (details are given below).
6. The swap yields a new matrix $A'$. Repeat steps 2 to 4 a total of $T$ times.

In our case, all samples are generated with $T = 1000$, such that we add one matrix $A'$ to our sample every 1000 swaps. To ensure that the Markov chain has reached equilibrium, we make an initial burn-in of $20T$ swaps before starting the sampling.

Note that the number of incoming and outgoing neighbors is the same before and after a swap. In this case, we say that the *topological degree sequence* is preserved. We use the term topological degree sequence in constrast with the *weighted degree sequences*, which are the sum of the row values in the jacobians, or the sum of its column values.

Say that we have picked edge $(j \to i)$ with weight $w_1$ and edge $(\ell \to k)$ with weight $w_2$. We choose one of the four following strategies to choose the new weights at step 4 of the algorithm:

1. (Preserved row weights) Edges $(j \to i, w_1)$ and $(\ell \to k, w_2)$ become $(\ell \to i, w_1)$ and $(j \to k, w_2)$. In other words, we set $A_{i\ell} = A_{ij} = w_1$ and $A_{kj} = A_{k\ell} = w_2$, then $A_{ij} = A_{k\ell} = 0$. This preserves row values, since rows $i$ and $k$ still respectively have an entry with weight $w_1$ and $w_2$.
2. (Preserved column weights) Edges $(j \to i, w_1)$ and $(\ell \to k, w_2)$ become $(\ell \to i, w_2)$ and $(j \to k, w_1)$. In other words, we set $A_{i\ell} = A_{k\ell} = w_2$ and $A_{kj} = A_{ij} = w_1$, then $A_{ij} = A_{k\ell} = 0$.

In this case, column values are preserved.

3. (Alternating row and column weight preservation) At every swap, the algorithm chooses between strategy 1 and 2 with probablity $1/2$. In this case, we preserve the values of the interaction strengths, but not across rows nor columns.

4. (Mixing weights) The algorithm takes the total weight $w = |w_1| + |w_2|$, the signs $s_1 = \text{sign}(w_1)$ and $s_2 = \text{sign}(w_2)$, then assigns a random fraction $r_1 \in [0, 1]$ of the total weight to edge $(\ell \to i)$ and the fraction $1 - r$ of the total weight to edge $(j \to k)$. More precisely, edges $(j \to i, w_1)$ and $(\ell \to k, w_2)$ become $(\ell \to i, s_{1,2}rw)$ and $(j \to k, s_{2,1}[1 - r]w)$. This preserves total weight sum and the number of negative and positive values in the weight distribution.

### III. COMPARISON OF FEEDBACK IN EMPIRICAL NETWORKS AND IN THEIR RANDOMIZED ENSEMBLES

The analysis performed in Fig. 3 of the main paper can be repeated on all networks from our dataset. To facilitate comparison across all 117 networks, we consider only the median value of each random sample. Furthermore, to facilitate comparisons across networks, we look at the ratio between the median value of the sample and the value of the empirical network. Thus, a ratio higher than 1 means that at least half of the randomized networks have a higher value than the empirical network, while a ratio lower than 1 means that at least half of the randomized networks have a lower value.

For each matrix $J$ of the dataset, we generate 100 randomized networks for the five random ensembles, then calculate the cycle weight sums from length 2 to 7, the feedbacks $F_k$ and the instabilities $\lambda_{\max}$ of every matrix. We pick the median of every sample, and then divide it by the cycle weight sums, feedback $F_k$ or instability calculated from the empirical matrix $J$.

Note that graphs 51, 52, 53 and 54 are excluded from the analysis since they don't have enough edges to allow edge swaps.

Figure SS2a shows the ratio between the median cycle sums in the randomized networks and the cycle sums of the corresponding food web. The ratios are usually higher than 1 and therefore the great majority of the 117 food webs have lower cycle sums than their randomized versions. This confirms the results observed in Fig. 3 of the main text with the Caribbean food web, and hints to the fact that empirical food webs are structured in a way that reduces the strength of the cycles. As observed in the Caribbean network, the only notable exception is in the case of the negative 2-cycles and positive 3-cycles, who are below the $y = \pm 1$ lines (the negative 2-cycle boxes being barely visible, near 0). This increased cycle strength translates into a higher feedback for the randomized networks, as can be observed in Fig. SS2b. Finally, the increased feedback is related to an increased instability, which we observe in Fig. SS2c. In summary, we observe that the vast majority of randomized networks are less stable than their empirical counterparts, and this is caused by the increased strength of the cycles.

Figure 3 of the main text showed that the feedback of the random ensemble with fixed row weights was closer to the empirical feedback than in the other ensembles. Our analysis on all networks shows that this pattern is not general to all food webs, and is therefore merely a result specific to the Caribbean food web.

The analysis of Fig. SS2 confirms many general results about the food webs we examine: First,

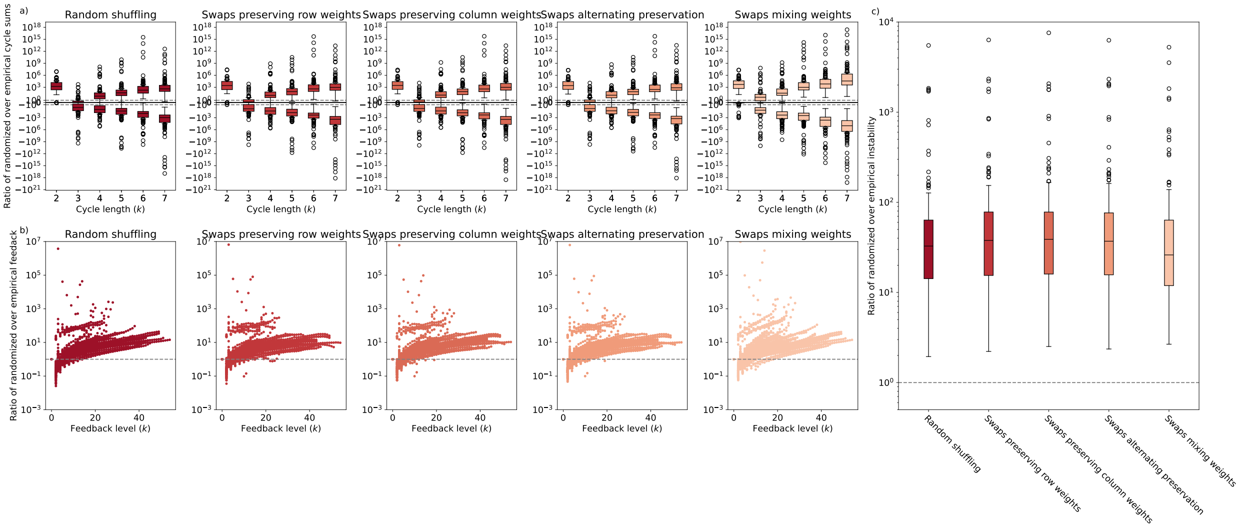


Fig. S2: Comparison of the cycle sums, feedbacks and instabilities of the 117 empirical networks to the median across samples of 100 randomized networks. **a)** Across the five upper subplots : Box plots of the cycle sum ratios for cycle lengths from 2 to 7. Negative and positive cycles and cycle sums are considered separately. One ratio is taken from the median across the cycle sums of the 100 random networks divided by the empirical cycle sum, and one box shows the distribution of the ratios across the 117 networks. Networks from the MCMC ensembles are separated by 1000 swaps, with a 20000 swaps burn-in. From left to right, the randomized ensembles are : Random shuffling, preserved row weights, preserved column weights, alternating preservation and mixing weights. The black line shows $y = 0$, while the gray dashed lines show $y = 1$ and $y = -1$. Ratios where the empirical cycle sum is null are excluded. **b)** Across the five lower subplots : Scatter plot of the ratios for feedbacks, against the feedback level $k$. For every $k$ value, 117 points are scattered, showing the ratio of the median feedback $F_k$ across 100 randomized networks, divided by $F_k$ of the empirical matrix. Only the absolute value of every feedback is considered in this analysis. Gray dashed lines shows $y = 1$. Ratios where the empirical feedback is null are excluded. **c)** Box plot of the ratios of median instabilities across the 100 randomized networks, divided by the empirical instability $\lambda_{\max}$. Again, the gray dashed line shows $y = 1$. Graph 113 is excluded since it has ratios higher than $10^{16}$.

cycles in empirical networks are weaker than expected in random networks, and that this leads to a lower feedback and a higher stability. Furthermore, negative 2-cycles and positive 3-cycles are stronger in empirical food webs. This tendency, already hinted by the alternating feedback patterns (discussed in Supp. Sec. I), is now confirmed.

### IV. CYCLE SUMS, FEEDBACK AND INSTABILITY IN UNSIGNED AND UNWEIGHTED NETWORKS

We test the effect of interaction weights and signs on the cycle sums, feedback and instability by comparing our current results, from weighted and signed networks, to results with unweighted and unsigned versions of the same networks. Alternating the different constraints, this yields four types of matrices :

1. Weighted and signed : the empirical food webs.
2. Unweighted and unsigned : binary matrices, where only the structure matters.
3. Unweigthed and signed : signed binary matrices, where the structure and the sign matter.
4. Weighted and unsigned : absolute values matrices, where the structure and the weights matter.

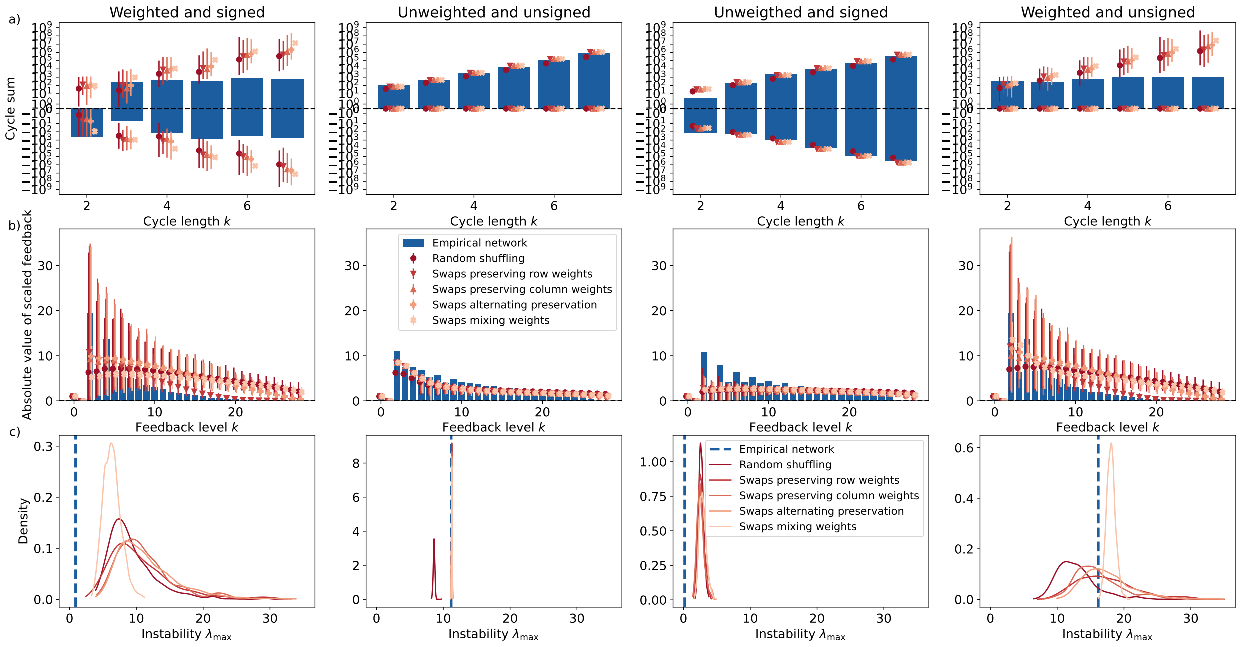



Fig. S3: Row a) Cycle sums for the four matrix types. In blue, the cycle sums for the Caribbean food web. In various shades of red, the median cycle sums values over 100 randomized networks. The error bars show the maximal and minimal values obtained in each sample. Values are shown in log scale, and sums are separated by negative and positive cycles. The black dashed line shows $y = 0$. Row b) Absolute values of the scaled feedback signature. Row c) In blue, the instability of the Caribbean food web. In various shades of red, kernel density estimator of the instability distribution across the different randomized samples.

We start by comparing the cycle sums, feedback and instability of the Caribbean food web. Figure S3 shows the cycle sums, the feedback and the instability of the empirical food web (across rows) depending on the matrix type it is converted to (across columns). At the same time, these properties are compared to the randomized networks, which are also converted to the matrix type of their respective column. Row a) shows that the cycles sums of the unweighted Caribbean food webs (cols. 2 and 3) are very close to the cycle sums in the random network. In contrast, in the weighted networks (cols. 1 and 4), the Caribbean food web has weaker cycles than expected by random. This observations shows that, rather than the presence or absence of cycles, it is the repartition of weights in said cycles that will determine their total strength.

Fig. S3a) also shows that the cycle sums in empirical unweighted matrices (cols. 2 and 3) grow with $k$, while they are bounded in the empirical weighted matrices (cols. 1 and 4). For the random matrices, the cycle sums grow with $k$ in all matrix types. Thus, cycle sums seem to be bounded only in the case of the weighted empirical matrices. This shows that the Caribbean food web has a particular distribution of weight that bound their cycle sums.

Fig. S3b shows the scaled feedback signature for the empirical and randomized versions and for all matrix types. As with the cycle sums, we observe that the feedback of the unweighted random matrices is closer to the feedback of the unweighted Caribbean food webs (cols. 2 and 3). In the same way, there is a stronger feedback in the weighted random matrices (cols. 1 and 4). We also observe that, as expected from equation (4) of the main text, the feedbacks are lower where the cycle sums are lower. Notably, the rapid decrease of feedback strength in the weighted Caribbean food webs (cols 1 and 4) comes from the fact that cycle sums are bounded.

Finally, Fig. S3c shows the instability for all matrices, matrix types and random ensembles. We can make two observations from this result: First, we observe that the unweighted matrices are more stable than their weighted counterpart (the unweighted col. 3 is more stable than the weighted col. 1, and the unweighted col. 2 is generally more stable than the weighted col. 4). This is expected from looking at the feedback signatures, as the feedback in the weighted networks is higher than in the unweigthed networks. This higher feedback comes from the strong interactions that push the strength of the cycles. While the weak interactions allow for weaker feedback of higher levels [64], in the case of the Caribbean food web, they are not sufficient to counteract the destabilizing effect of the strong lower level feedback.

The second observation we make from Fig. S3c is that the signed matrices (cols. 1 and 3) are more stable than their unsigned counterparts (cols. 2 and 4). This is expected from the feedback modes, as negative feedbacks are necessary to have a more stable system. Furthermore, we observe that the signed Caribbean food webs are more stable than their randomized versions (cols. 1 and 3). This is not the case in the unsigned matrices (cols. 2 and 4), and shows that even without weights, the placement of the signs in the Caribbean food web play a major role in determining stability.

Figure S4 generalizes the results of the Caribbean food web to all the food webs of the dataset. Similarly to Fig. S2 it shows the ratio between the median value over the randomized samples and the value of the empirical food web. The results confirm the previous observations made from the Caribbean food web: Unweighted empirical food webs have a feedback that is closer to their randomized versions than in the weighted case (comparing unweighted rows 2 and 3 with weighted rows 1 and 4). This confirms that it is not the structure, but rather how the weights are placed in the cycles that mitigates the feedback in empirical foodwebs. The figure further shows across all food webs that only the signed matrices are more stable than their random counterparts (rows 1 and 3). Therefore, the stability of the empirical food webs comes in part from the signs of their cycles.

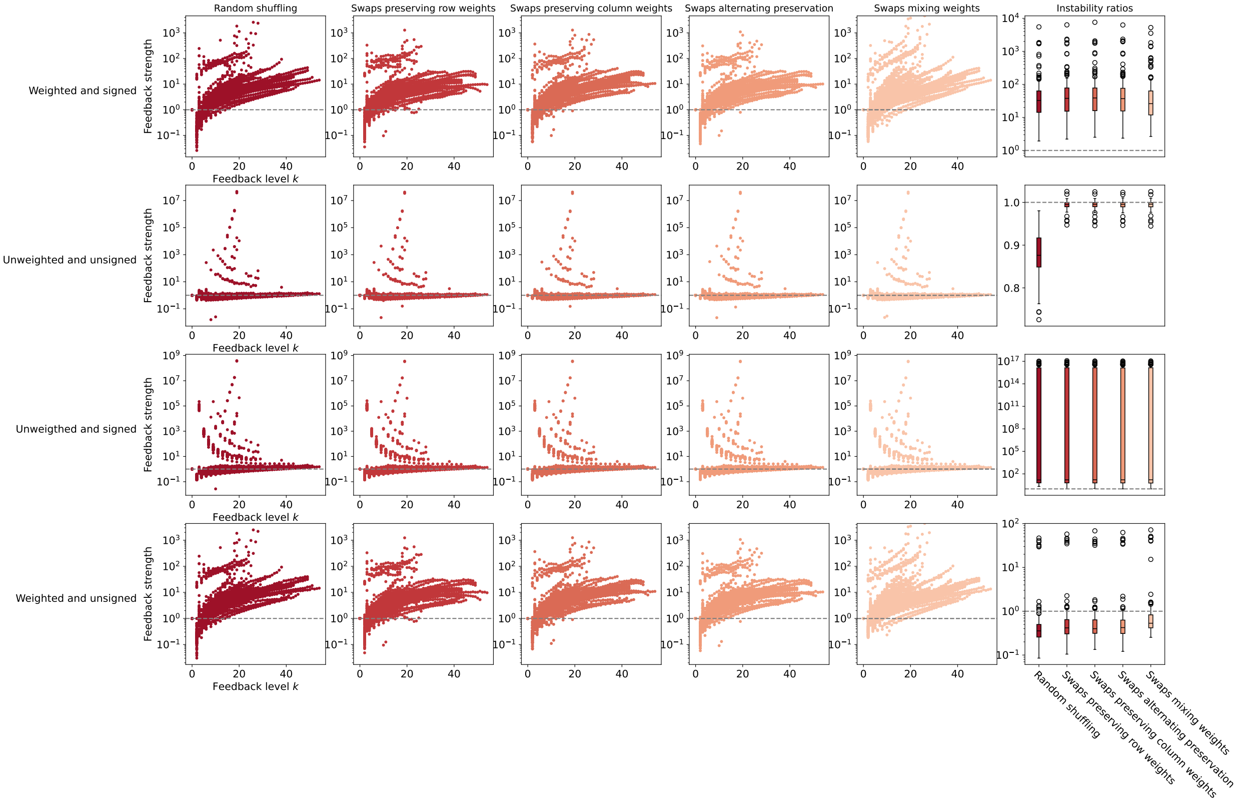



Fig. S4: First five columns: Ratio of the median feedback across random samples over the feedback of the empirical foodwebs. Each point represents the ratio for one feedback level for one food web. Values are shown in log scale, and the grey dashed lines show when the ratio is equal to 1. Every column shows the results for a different random ensemble written at the top. Every row shows the results for a different matrix typ written on the left. Last column: Box plot of the ratios of the median instability across random samples over the instability of the empirical foodweb. All random ensembles are shown on the same figure, with the label written at the very bottom of the column. The grey dashed lines show when the ratio equals 1.

#### V. COMPARISON OF IN-OUT-DEGREE PRODUCT WITH RANDOMIZED ENSEMBLES

The analysis of Fig. 4 of the main paper is repeated for all randomized ensembles in Fig. S5. We observe a decrease of the proportion of species with a product lower than 0.005 in the random networks compared to the empirical ones, showing that the structure of the empirical networks enforce a stronger bound on said products.

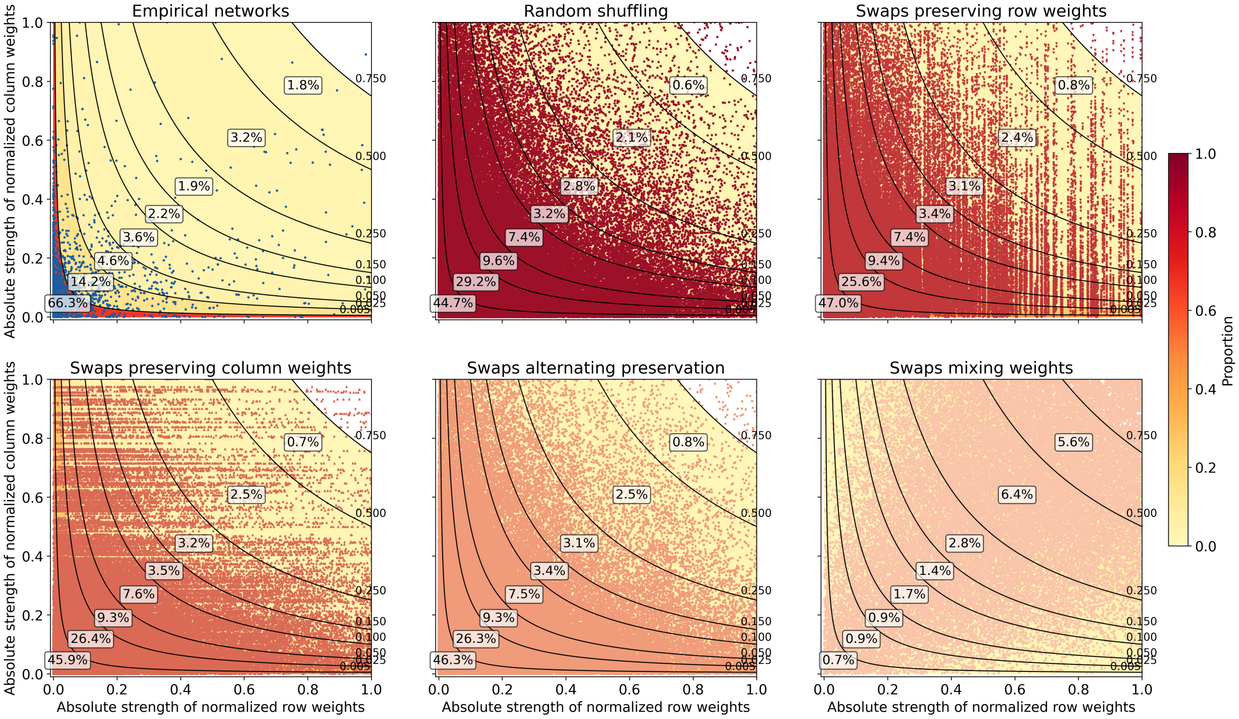


Fig. S5: Scatter plots of the total absolute strength of the in-weights and out-weights of every species in the normalized jacobians, for empirical networks and their randomized versions. The white boxes show the proportion of species who lie within the region delimited by the isoclines.

### VI. NO CORRELATION BETWEEN INSTABILITY, PAIRWISE CORRELATION AND FEEDBACK OF ORDER 2

Figures S6a–b show an absence of correlation between the instability of our food webs and the feedback $F_2$, as well as an absence of correlation between instability and the pairwise correlation coefficient $\rho$ [88]. Thus, in our dataset, instability cannot be reliably predicted from pairwise measures only. As explained in the main text, this can be explained from theory by considering that for negative $F_2$ and negative $\rho$, eigenvalues are only pushed along the imaginary axis. Since they do not directly affect the real axis, these measures give no information about instability. Pairwise correlation or $F_2$ can give information about instability in the case of positive $F_2$ or $\rho$, but these values are always negative in our dataset. Figures S6 c–d show that these measures are better correlated to the spread on the imaginary axis, through the topmost eigenvalue $\max_i(\mathrm{Im}(\lambda_i))$.

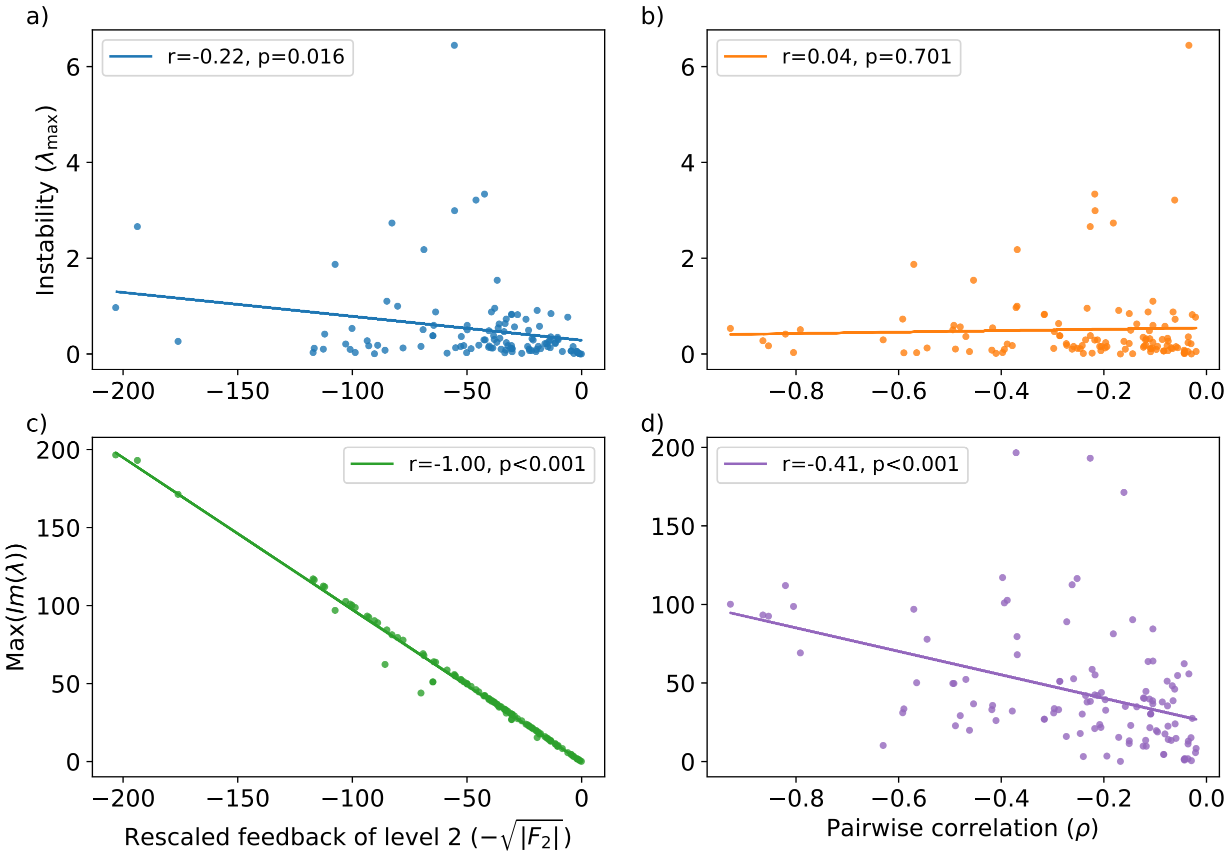


Fig. S6: a) Scatter plot of the feedback of order 2 against instability in all empirical networks. b) Scatter plot of the pairwise correlation against instability. c) Scatter plot of the feedback of order 2 against the topmost eigenvalue. d) Scatter plot of the pairwise correlation against the topmost eigenvalue. In all plots, a linear fit is shown, and its pearson correlation coefficient $r$ and p-value are shown in the legend.

#### VII. ESTIMATING STABILITY FROM PAIRWISE CORRELATION AND NEUTEL RATIO

We focus on two proxies of stability that were proposed in the literature, namely a proxy for stability that uses pairwise correlation [88] and the Neutel ratio [62]. Respectively, we approximate instability $\lambda_{\max}$ as

$$\lambda_{\max} \approx \sqrt{SV}(1 + \rho) - E \tag{1}$$

where $S$ is the number of species, $E$ and $V$ are respectively the mean and the variance of the off-diagonal elements (interaction strengths), and $\rho$ is the Pearson correlation coefficient of these off-diagonal elements. Then, we also approximate stability as

$$\lambda_{\max} \approx \sqrt[3]{\left|\frac{F_3}{F_2}\right|} \tag{2}$$

which uses the feedbacks of level 3 and 2.

In Fig. S7, we show how the proxies for stability compare to the real stability $\lambda_{\max}$ calculated from the food webs, thus reproducing the results of [63] with a larger dataset. We observe that the Neutel ratio has a strong correlation with stability, while the proxy based on pairwise correlation only has a small correlation. This is expected, as the latter proxy was devised for random matrices, and is not designed to evaluate the stability of empirical matrices with specific structures.

While the Neutel ratio correlates well with stability, we can observe that it is underestimated or overestimated in many networks. The measure is not perfect, and it has notably been shown that it introduces a bias when the number of species increases [85]. This experiment shows that there is still a possibility of finding a more accurate proxy for stability, that could evaluate empirical stability from small structures in a large network.

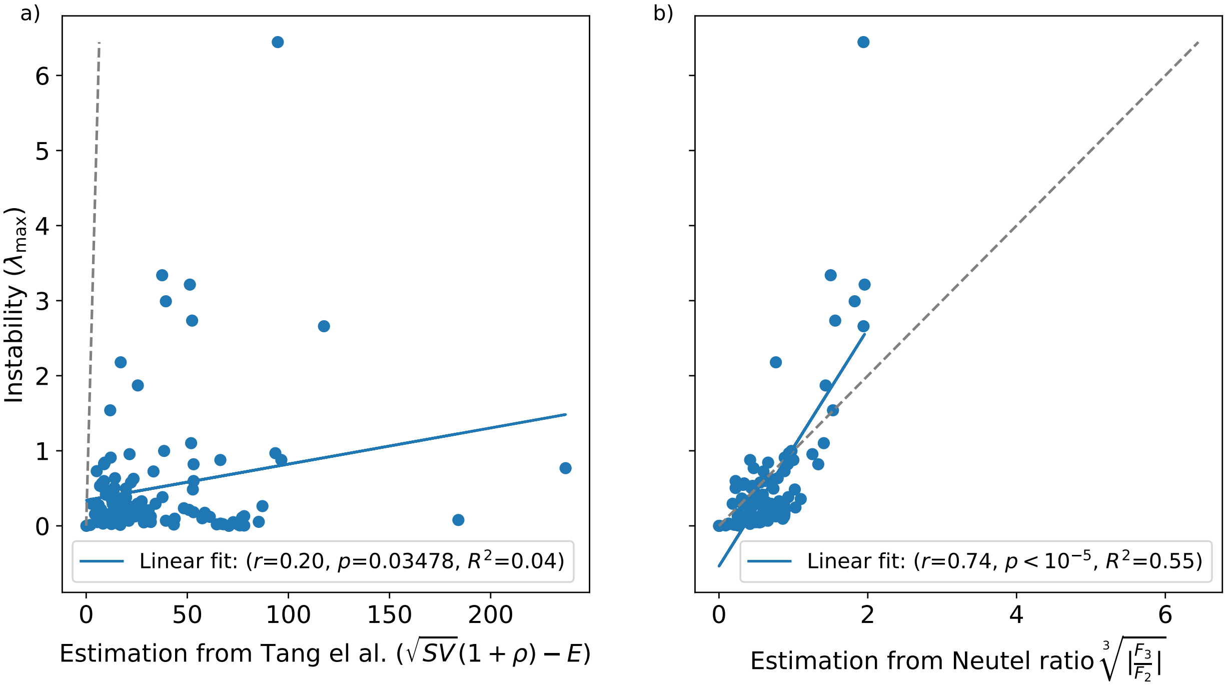


Fig. S7: **a)** Empirical instability $\lambda_{\max}$ against the estimation from equation 1. **b)** Empirical instability $\lambda_{\max}$ against the estimation from equation 2. The gray dashed lines show the $y = x$ line, and the blue lines show the linear fits on the data, with pearson correlation $r$, $p$-value and coefficient of variation $R^2$ in the legend.

### VIII. FASTER CALCULATION OF DISJOINT CYCLE CONTRIBUTIONS TO FEEDBACK

Estimating the feedback contribution of all cycles and disjoint unions of cycles in equation (4) of the main text requires iterating over all cycles, combining them with all other cycles to verify which combinations are disjoint, and then calculating their combined strength. A naive computation enumerating all combinations would grow combinatorially with the number of cycles and would become intractable even for networks of 20 species. We present in this section the strategy used for the calculations in the main paper, which reduces considerably the amount of iterations and the computing time.

#### 1. Replacing cycles with nodesets

We first consider the fact that two cycles are disjoint only if their *nodesets* (the set of nodes they visit) differ. We can therefore combine different cycles that have the same nodesets to reduce the number of objects that the algorithm needs to iterate on. By defining the strength of a nodeset as the sum of the strengths of its cycles, we can calculate the total contribution of cycle combinations by multiplying the nodeset strengths. This calculation is exact (by the property of distribution of the multiplication), reduces the amount of disjointness verifications needed and the total amount of mathematical operations, and is finally less expensive in memory since it does not require to track all the cycles and their strengths. We can quickly estimate that if all cycles existed for a nodeset of size $k$, the method would pass from comparing $(k-1)!$ terms (every possible cycle) to only one term for the entire nodeset, which repeated through all the $\sum_k \binom{n}{k}$ possible nodesets of a network becomes a significant gain in efficiency. A small example of the nodeset approach is illustrated in Fig. S8.

#### 2. Calculating the nodeset weigths

Enumerating all cycles on a network can quickly become expensive, as the number of cycles usually grows exponentially with the number of nodes. Instead, nodeset weights are calculated without ever enumerating the cycles. This is done through a dynamic programming algorithm adapted from the Held-Karp algorithm [33].

Given a nodeset $M = \{v_1, v_2, v_3, \ldots, v_m\}$, we could naively calculate its total strength by

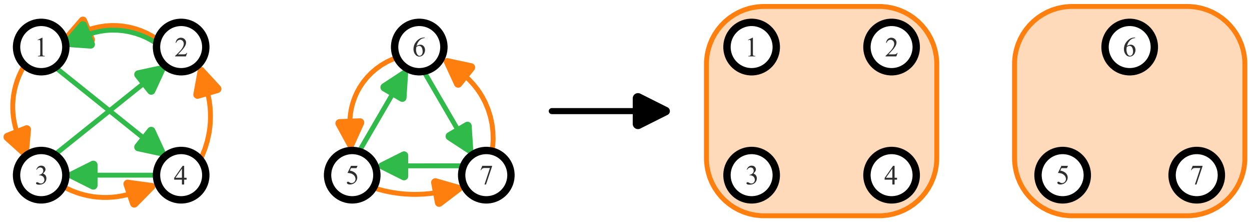



$W_1 = w_{13}w_{34}w_{42}w_{21}$
$W_2 = w_{14}w_{43}w_{32}w_{21}$

$W_3 = w_{57}w_{76}w_{65}$
$W_4 = w_{56}w_{67}w_{75}$

$W_A = W_1 + W_2$

$W_B = W_3 + W_4$

$W_{tot} = W_1W_3 + W_1W_4 + W_2W_3 + W_2W_4$

$W_{tot} = W_AW_B = (W_1 + W_2)(W_3 + W_4)$

Fig. S8: Small example of two disjoint nodesets that each contain two cycles. On the left: The set of nodes $\{1, 2, 3, 4\}$ contains a cycle going respectively through nodes 1-3-4-2-1, and another going through nodes 1-4-3-2-1, respectively with strengths $W_1$ and $W_2$. The set of nodes $\{5, 6, 7\}$ contains the cycles 5-7-6-5 and 5-6-7-5, respectively with strengths $W_3$ and $W_4$. Weights $w_{ij}$ correspond to the weight of edges $(i \to j)$. On the right: The pairs of disjoint cycles are combined in nodeset $A = \{1, 2, 3, 4\}$ with strength $W_A = W_1 + W_2$ and nodeset $B = \{5, 6, 7\}$ with strength $W_B = W_3 + W_4$. Thus, an algorithm iterating on all cycles only needs to make one disjointness verification on nodesets $A$ and $B$, instead of $\binom{4}{2}$ verifications on cycles 1, 2, 3 and 4.

multiplying the edgeweights on all permutations of the nodes of $M$, such that

$$w(M) = \sum_{\sigma(M)} \prod_{v_i \in \sigma(M)} w_{v_{i-1}, v_i}$$

with $\sigma(M)$ being one of the $(m-1)!$ permutations of $M$. This way, only the complete cycles would contribute to the sum, ensuring the calculation of $w(M)$ without explicitly iterating on the cycles. The Held-Karp-inspired algorithm improves the combinatorial scaling of this sum into an exponential one by regrouping, and keeping in memory, the paths of length lower than $m$.

More explicitly, we choose $v_1$ to be the lowest-labelled node of $M$, and then define a *state* of $v_1$ as a pair $(R, u)$ where $R$ is a fraction of the nodes (a subset) of $M$ and $u$ is the node at which the state currently finishes. We group all paths that start at $v_1$, use all nodes of $R$ and finish at $u$ in the state $(R, u)$. The weight $w(R, u)$ will be the sum of all these path weights. Let $x$ be the previous terminal node of the state before $(R, u)$. Then, the weight of $(R, u)$ follows the recurrence

$$w(R, u) = \sum_{x \in R \setminus \{u\}} w(R \setminus \{u\}, x) \cdot w_{xu} \tag{3}$$

where $w_{xu}$ is the weight of edge $(x \to u)$ and the $R \setminus \{u\}$ is the set $R$ without node $u$. The algorithm consists in calculating the initial states with only one edge, then the ones with two edges, and so on, and then to close the nodeset $M$ with

$$w(M) = \sum_{u \in R} w(R, u) \cdot w_{u,v_1}, \tag{4}$$

where $R$ would be the set containing all nodes of $M$ except $v_1$.

This algorithm is a gain in performance, as it iterates on $\mathcal{O}(2^n n^2)$ states of the network rather than on the $\mathcal{O}(n!)$ permutations. Its counterpart is that it necessitates to keep in memory all the state weights. This memory requirement has not been a problem for the small graphs we considered in the main text, but could become an issue in larger networks.

##### 3. Enumerating disjoint nodesets and their strengths

Once all nodesets have their total weight, counting the sum of disjoint cycles in a graph becomes a matter of enumerating all unions of disjoint nodesets and multiplying their weight. This enumeration is done by first ordering nodesets by their lowest-labelled node, and then performing a depth-first search where the next nodeset in a branch needs to have a node labelled higher than the lowest-labelled node of the current nodeset. This ensures a complete enumeration of all possible nodeset unions, without repetition.

### IX. ERROR IN STABILITY ESTIMATION DOES NOT DECREASE MONOTONICALLY

Restricting the estimation of stability analysis to one specific graph shows non-monotonous patterns when gradually allowing for longer cycles, such that adding more cycles does not always directly give a better approximation of instability. Figure S9 shows estimation details for two graphs, respectively the food webs of Lake Malawi ($n = 8$, index 50) and West Greenland Shrimp Pound ($n = 11$, index 109). In both cases, we observe that the observation gets momentarily worse when adding cycles of a specific length, even though the estimation becomes accurate when allowing very long cycles.

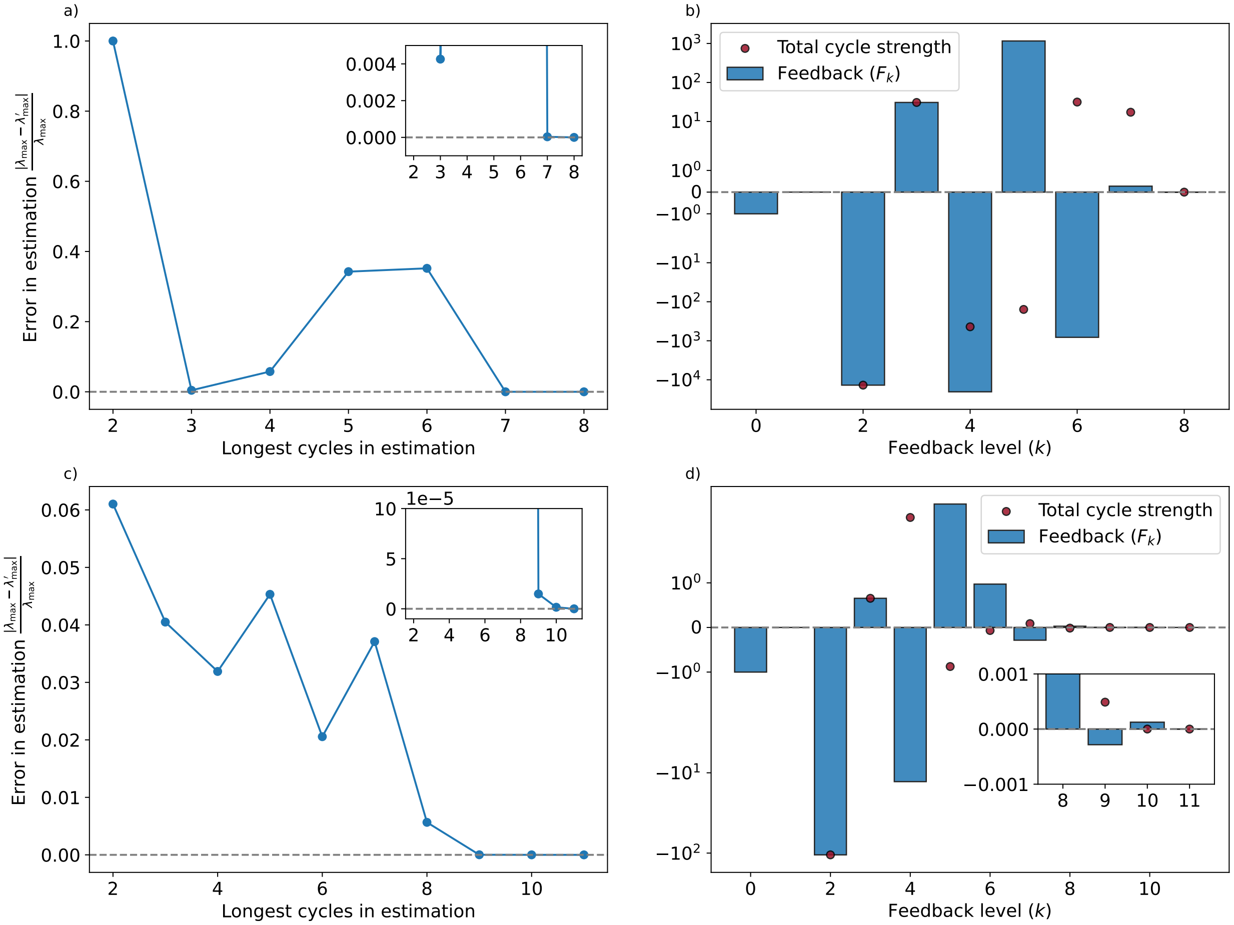


Fig. S9: a) & c) Error on estimation of instability vs. the maximum length of the cycles included in the estimation, respectively for the Lake Malawi and West Greenland food webs. b) & d) Feedback signature and sum of $k$-cycles strengths for the two food webs.

For example, in the case of Lake Malawi, the very good approximation from $F_k^{2,3}$ (less than 0.4% error) is shown to be a coincidence, since adding combinations of 4-, 5- or 6-cycles to the calculation makes for a worse estimation of instability. In this case, it is necessary to consider up to the 7-cycles to obtain a good and robust estimation of $\lambda_{\max}$.

In the same way, in the case of the West Greenland Shrimp Pound, the estimation gets worse when adding 5-cycles and 7-cycles. The strong and robust approximation (error less than $1e-3\%$ that does not go back up) only comes after adding the 9-cycles. Again, in this case, we observe that the longer cycles are necessary to obtain a good estimation of $\lambda_{\max}$.

The necessity for longer cycles is not obvious from their strengths, which are very low compared to the ones of shorter cycles. In the same way, in the two food webs, feedback at higher orders is very low compared to lower feedback orders. Despite this, we observe from that longer cycles sometimes play an important role in determining a system's instability.

### X. METADATA ON EMPIRICAL NETWORKS

We use the empirical food webs from Jacquet et al.'s work on complexity [37]. We reproduce the metadata table here to clarify the reference index of specific graphs used in the analyses. For each network, we give the reference index in the paper, the name, the number of species $n$, the connectance $C$, the standard deviation of interaction strengths and the reference for the original data.

| **Index** | **Name** | **n** | **C** | $\sigma$ | **Reference** |
| --- | --- | --- | --- | --- | --- |
| 1 | Alaska Prince William Sound OM | 18 | 0.333333 | 12.790662 | Dalsgaard et al. 1997 [23] |
| 2 | Alto Golfo De California | 28 | 0.530612 | 2.996768 | Morales-Zarate et al. 2004 [54] |
| 3 | Antarctica Weddel Sea | 19 | 0.249307 | 4.354064 | Jarre-Teichmann et al. 1997 [38] |
| 4 | Bali Strait | 13 | 0.579882 | 16.620196 | Buchary et al. 2002 [15] |
| 5 | Bay Of Biscay 1998 | 36 | 0.623457 | 2.584245 | Ainsworth et al. 2001 [2] |
| 6 | Bay Of Somme | 8 | 0.406250 | 117.944384 | Rybarczyk et al. 2003 [81] |
| 7 | Black Sea | 9 | 0.419753 | 21.204026 | Orek 2000 [70] |
| 8 | Brunei Darussalam, China Sea | 12 | 0.611111 | 19.986205 | Silvestre et al. 1993 [84] |
| 9 | Campeche Bank, Golf of Mexico | 18 | 0.506173 | 7.071603 | Vega-Cendejas et al. 1993 [91] |
| 10 | Campeche Sound | 24 | 0.520833 | 5.347523 | Zetina-Rejon M.J. et al. 2003 [98] |
| 11 | Cape Verde | 24 | 0.496528 | 13.887610 | Stobberup et al. 2004 [87] |
| 12 | Caribbean | 28 | 0.308673 | 4.545962 | Melgo et al. 2009 [59] |
| 13 | Celestun | 15 | 0.506667 | 4.428928 | Chavez et al. 1993 [21] |
| 14 | Central Atlantic 50s | 37 | 0.289262 | 4.006869 | Vasconcellos & Watson 2004 [90] |
| 15 | Central Chile 1992 | 20 | 0.270000 | 12.211215 | Neira et al. 2004 [61] |
| 16 | Central Gulf Of California | 25 | 0.371200 | 5.864668 | Arreguin-Sanchez et al. 2002 [9] |
| 17 | Central Pacific,sharks | 21 | 0.589569 | 4.345439 | Kitchell et al. 2002 [39] |
| 18 | Chesapeake Present | 44 | 0.193182 | 19.368993 | Christensen et al. 2009 [22] |
| 19 | Darwin Harbour, Australia | 20 | 0.490000 | 6.550562 | Martin 2005 [50] |
| 20 | Eastern Scotian Shelf 90s | 38 | 0.591413 | 1.516558 | Bundy 2004 [17] |
| 21 | Eastern Tropical Pacific | 38 | 0.414127 | 25.541056 | Olson & Walters 2003 [68] |
| 22 | Etang de Thau, France | 10 | 0.780000 | 1.652373 | Palomares et al. 1993 [71] |
| 23 | Gambia 1986 | 21 | 0.390023 | 10.502161 | Mendy 2004 [53] |
| 24 | Gambia 1992 | 21 | 0.390023 | 10.503087 | Mendy 2004 [52] |
| 25 | Gambia 1995 | 21 | 0.380952 | 10.624297 | Mendy 2004 [52] |
| 26 | Gironde Estuary, France | 16 | 0.390625 | 7.795227 | Lobry 2004 [44] |
| 27 | Golfo Dulce, Costa Rica | 20 | 0.540000 | 9.175818 | Wolff et al. 1996 [96] |
| 28 | Guinee 1985 | 43 | 0.435911 | 5.896999 | Guenette & Diallo 2004 [32] |

Metadata table – continued from previous page

| **Index** | **Name** | **S** | **C** | $\sigma$ | **Reference** |
|---|---|---|---|---|---|
| 29 | Guinee 1998 | 43 | 0.430503 | 5.933611 | Guenette & Diallo 2004 [32] |
| 30 | Guinee Bissau 1991 | 30 | 0.431111 | 7.217807 | Amorim et al. 2003 [3] |
| 31 | Gulf of Salamanca, Up-welling | 17 | 0.588235 | 8.292085 | Duarte & Garcia 2004 [28] |
| 32 | High Barents Sea AllJuvs1990 | 15 | 0.488889 | 4.794288 | Blanchard et al. 2002 [12] |
| 33 | High Barents Sea Final 1990 | 38 | 0.347645 | 3.441092 | Blanchard et al. 2002 [12] |
| 34 | Huizache Caimanero, Mexico | 25 | 0.508800 | 2.870186 | Zetina-Rejon et al. 2004 [97] |
| 35 | Iceland Fisheries | 20 | 0.535000 | 2.042509 | Buchary 2001 [15] |
| 36 | Iceland Fisheries | 20 | 0.535000 | 2.022339 | Buchary 2001 [15] |
| 37 | Jalisco y Colima | 36 | 0.441358 | 3.389021 | Galvan-Pina 2005 [29] |
| 38 | Kuala Terengganu, Malaysia | 12 | 0.611111 | 20.299644 | Liew & Chan 1987 [42] |
| 39 | Kuosheng Bay, Taiwan | 16 | 0.281250 | 18.321136 | Lin et al. 2004 [43] |
| 40 | Lagoon of Venice | 15 | 0.320000 | 1.158843 | Carrer & Opitz 1999 [19] |
| 41 | Laguna De Bay, Philippines, 1950 | 20 | 0.335000 | 23.390445 | Delos Reyes 1995 [26] |
| 42 | Laguna De Bay, Philippines, 1980 | 16 | 0.328125 | 37.422305 | Delos Reyes & Martens 1994 [27] |
| 43 | Laguna De Bay, Philippines, 1990 | 19 | 0.326870 | 31.598703 | Delos Reyes 1995 [26] |
| 44 | Lake Aydat, France | 10 | 0.660000 | 16.641398 | Reyes-Marchant et al. 1993 [77] |
| 45 | Lake Chad, Africa | 14 | 0.591837 | 16.274529 | Palomares et al. 1993 [72] |
| 46 | Lake George, Uganda | 13 | 0.662722 | 13.274164 | Moreau et al. 1993 [55] |
| 47 | Lake Kariba, Africa | 9 | 0.345679 | 17.867175 | Machena et al. 1993 [45] |
| 48 | Lake Kinneret, Israel | 13 | 0.390533 | 58.887550 | Walline et al. 1993 [94] |
| 49 | Lake Malawi, Africa | 25 | 0.377600 | 30.604239 | Nsiku 1999 [65] |
| 50 | Lake Malawi 2, Africa | 8 | 0.593750 | 43.516279 | Degnbol 1993 [25] |
| 51 | Lake Tanganyka, Africa, 1975 | 6 | 0.777778 | 27.869899 | Moreau et al. 1993 [57] |
| 52 | Lake Tanganyka, Africa, 1981 | 6 | 0.777778 | 21.148227 | Moreau et al. 1993 [57] |
| 53 | Lake Turkana, Kenya, 1973 | 7 | 0.489796 | 12.818667 | Kolding 1993 [40] |
| 54 | LakeTurkana, Kenya, 1987 | 7 | 0.489796 | 12.305465 | Kolding 1993 [40] |
| 55 | Lake Victoria, Africa, 1971 | 15 | 0.675556 | 11.582907 | Moreau et al. 1993 [56] |
| 56 | Lake Victoria, Africa, 1985 | 15 | 0.711111 | 11.286460 | Moreau et al. 1993 [56] |
| 57 | Looe Key, Florida, USA | 19 | 0.531856 | 10.809151 | Venier & Pauly 1997 [92] |
| 58 | Low Barents Sea 1995 | 38 | 0.353186 | 3.415016 | Blanchard et al. 2002 [12] |
| 59 | Low Barents Sea Juvs 1995 | 15 | 0.480000 | 4.945700 | Blanchard et al. 2002 [12] |
| 60 | Mandinga Lagoon, Mexico | 19 | 0.326870 | 10.408141 | De La Cruz-Aguero 1993 [24] |
| 61 | Maputo Bay, Mozambique | 9 | 0.518519 | 42.285390 | De Paula e Silva et al. 1993 [76] |
| 62 | Mid Atlantic Bight | 54 | 0.377229 | 5.009427 | Okey 2001 [66] |
| 63 | Monterey Bay, California | 15 | 0.328889 | 23.382417 | Olivieri et al. 1993 [67] |

Metadata table – continued from previous page

| **Index** | **Name** | **S** | **C** | $\sigma$ | **Reference** |
| --- | --- | --- | --- | --- | --- |
| 64 | Moorea Barrier reef | 45 | 0.336790 | 8.463594 | Arias-Gonzalez et al. 1997 [6] |
| 65 | Moorea Fringing reef | 42 | 0.327664 | 7.172079 | Arias-Gonzalez et al. 1997 [6] |
| 66 | Morocco 1984 | 37 | 0.439737 | 3.902629 | Stanford et al. 2001 [86] |
| 67 | Newfoundland Grand Banks 1900 | 49 | 0.434819 | 2.762466 | Heymans & Pitcher 2002 [34] |
| 68 | Newfoundland Grand Banks mid-1980s | 30 | 0.573333 | 2.305855 | Bundy 2002 [16] |
| 69 | Newfoundland Grand Banks mid-1980s | 49 | 0.434819 | 2.845637 | Heymans & Pitcher 2002 [35] |
| 70 | Newfoundland Grand Banks mid-1990s | 49 | 0.439817 | 2.803254 | Heymans & Pitcher 2002 [35] |
| 71 | North Atlantic 1950s | 37 | 0.287801 | 5.048180 | Vasconcellos & Watson 2004 [90] |
| 72 | North Atlantic 1990s | 37 | 0.287801 | 5.060013 | Vasconcellos & Watson 2004 [90] |
| 73 | Northwest Africa | 26 | 0.281065 | 20.977288 | Morissette et al. 2010 [60] |
| 74 | Orbetello Lagoon | 11 | 0.347107 | 11.489294 | Brando et al. 2004 [14] |
| 75 | Pallude Della Rosa Lagoon Venice | 11 | 0.247934 | 0.068317 | Carreer et al. 2000 [20] |
| 76 | Patos Lagoon Estuary | 23 | 0.506616 | 17.569265 | Betito & Castro 1995 [11] |
| 77 | Peruvian upwelling system 1950s | 19 | 0.415512 | 27.233517 | Jarre-Teichmann 1997 [38] |
| 78 | Peruvian upwelling system 1960s | 19 | 0.421053 | 25.671029 | Jarre-Teichmann 1997 [38] |
| 79 | Ria Formosa | 13 | 0.615385 | 23.935944 | Gamito & Erzini 2005 [30] |
| 80 | Sakumo Lagoon, Ghana | 12 | 0.277778 | 36.002511 | Pauly 2002 [73] |
| 81 | San Pedro Bay, Leyte, Philippines | 15 | 0.631111 | 9.228707 | Campos 2003 [18] |
| 82 | Seine Estuary | 14 | 0.408163 | 20.215420 | Rybarczyk & Elkaim 2003 [80] |
| 83 | Sene-Gambia | 16 | 0.414062 | 27.143351 | Samb & Mendy 2004 [82] |
| 84 | Sierra Leone 1964 | 43 | 0.401298 | 6.907867 | Heymans & Vakily 2004 [36] |
| 85 | Sierra Leone 1978 | 43 | 0.406706 | 6.896054 | Heymans & Vakily 2004 [36] |
| 86 | Sierra Leone 1990 | 43 | 0.407788 | 6.896299 | Heymans & Vakily 2004 [36] |
| 87 | Sonda de Campeche | 18 | 0.623457 | 6.218350 | Manickchand-Heileman et al. 1998 [46] |
| 88 | Southern Brazil | 12 | 0.458333 | 21.951292 | Vasconcellos & Gasalla 2001 [89] |
| 89 | Southern Gulf St Lawrence 1980 | 29 | 0.520809 | 2.111825 | Savenkoff et al. 2004 [83] |
| 90 | South Pacific, marine mammals | 42 | 0.327664 | 7.172079 | Morissette (unpublished data) |
| 91 | Southwest Coast Of India | 10 | 0.540000 | 17.250198 | Vivekanandan et al. 2003 [93] |
| 92 | SriLanka Lake Prakrama Samudra | 16 | 0.375000 | 72.833333 | Moreau et al. 2001 [58] |
| 93 | Strait Of Georgia | 26 | 0.461538 | 9.885574 | Martell et al. 2002 [49] |
| 94 | Subantartic Plateau New Zealand | 17 | 0.262976 | 66.689414 | Bradford-Grieve et al. 2003 [13] |
| 95 | Tamiahua Lagoon, Golf of Mexico | 12 | 0.625000 | 6.463581 | Abarca-Arenas & Valero-Pacheco 1993 [1] |
| 96 | Tampa Bay | 51 | 0.279892 | 4.441927 | Walters et al. 2005 [95] |
| 97 | Tampamachoco Lagoon, Mexico | 22 | 0.359504 | 7.945013 | Rosado-Solorzano & Guzman del Proo 1998 [79] |
| 98 | Terminos Lagoon, Gulf of Mexico | 19 | 0.653740 | 3.933829 | Manickchand-Heileman et al. 1998 [47] |

Metadata table – continued from previous page

| **Index** | **Name** | **S** | **C** | $\sigma$ | **Reference** |
|---|---|---|---|---|---|
| 99 | Terminos Lagoon, seagrass | 15 | 0.515556 | 10.996667 | Rivera-Arriaga et al. 2003 [78] |
| 100 | UK Virgin Islands, Caribbean | 20 | 0.545000 | 10.163963 | Opitz 1993 [69] |
| 101 | Upper Parana River Floodplain | 39 | 0.206443 | 8.991697 | Angelini & Agostinho 2005 [4] |
| 102 | Veli Lake, India | 13 | 0.449704 | 31.915842 | Aravindan 1993 [5] |
| 103 | West Coast of Greenland | 21 | 0.503401 | 5.063633 | Pedersen & Zeller 2001 [75] |
| 104 | West Coast of Sabah | 28 | 0.482143 | 14.304816 | Garces et al. 2003 [31] |
| 105 | West Coast of Sarawak | 28 | 0.482143 | 14.298171 | Garces et al. 2003 [31] |
| 106 | West Coast of Vancouver Island | 14 | 0.612245 | 15.844198 | Martell 2002 [48] |
| 107 | Western Bering Sea | 33 | 0.394858 | 3.585422 | Aydin et al. 2002 [10] |
| 108 | Western Gulf of Mexico | 23 | 0.446125 | 5.834793 | Arreguin-Sanchez et al. 1993 [8] |
| 109 | West Greenland, Shrimp Pound | 11 | 0.479339 | 2.437175 | Pedersen 1994 [74] |
| 110 | Yucatan shelf, Gulf of Mexico | 20 | 0.525000 | 10.381282 | Arreguin-Sanchez et al. 1993 [7] |
| 111 | Arctic islands, Alert | 17 | 0.256055 | 32.996157 | Legagneux et al. [41] |
| 112 | Arctic islands, Svalbard | 14 | 0.265306 | 33.429595 | Legagneux et al. [41] |
| 113 | Arctic islands, Yamal | 23 | 0.291115 | 24.296755 | Legagneux et al. [41] |
| 114 | Arctic islands, Zackenberg | 17 | 0.269896 | 31.901929 | Legagneux et al. [41] |
| 115 | Arctic islands, Herschel | 24 | 0.270833 | 26.547260 | Legagneux et al. [41] |
| 116 | Arctic islands, Bylot | 18 | 0.351852 | 31.570352 | Legagneux et al. [41] |
| 117 | Arctic islands, Nenetsky | 24 | 0.288194 | 22.881479 | Legagneux et al. [41] |

---

[11] R. Betito and L. A. B. Castro. Um modelo ECOPATH II do estuário da Lagoa dos Patos: uma avaliação preliminar. In *XI Encontro Brasileiro de Ictiologia*, Campinas, 1995.

[17] A. Bundy. Mass balance models of the eastern Scotian Shelf before and after the cod collapse and other ecosystem changes. Canadian Technical Report of Fisheries and Aquatic Sciences 2520, Fisheries and Oceans Canada, 2004. URL publications.gc.ca/pub?id=9.616879&sl=0.

[29] V. H. Galván Piña. *Impacto de la pesca en la estructura, función y productividad del ecosistema de la plataforma continental de las costas de Jalisco y Colima, México*. PhD thesis, Instituto Politécnico Nacional, Mexico, 2005.

*1985, 1900 and 1450*, number 10(4) in Fisheries Centre Research Reports, pages 5–43. 2002. URL https://dx.doi.org/10.14288/1.0074768.

[44] J. Lobry. *Quel référentiel de fonctionnement pour les écosystèmes estuariens?* PhD thesis, University of Bordeaux, France, 2004.

[45] C. Machena, J. Kolding, and R. A. Sanyanga. A preliminary assessment of the trophic structure of lake kariba, africa. In V. Christensen and D. Pauly, editors, *Trophic Models of Aquatic Ecosystems*, ICLARM Conference Proceedings, pages 130–137. ICLARM, Manila, 1993. URL https://hdl.handle.net/20.500.12348/2905.

[46] L. A. S. Manickchand-Heileman, S. and E. Escobar. A preliminary trophic model of the continental shelf, south-western Gulf of Mexico. *Estuarine, Coastal and Shelf Science*, 46:885–899, 1998. URL https://www.sciencedirect.com/science/article/abs/pii/S0272771497903243.

[47] S. Manickchand-Heileman, F. Arreguin-Sanchez, A. Lara-Dominguez, and L. A. Soto. Energy flow and network analysis of Terminos Lagoon, SW Gulf of Mexico. *Journal of Fish Biology*, 53:179–197, 1998. URL https://onlinelibrary.wiley.com/doi/abs/10.1111/j.1095-8649.1998.tb01026.x.

[48] S. Martell. *Variation in pink shrimp populations off the west coast of Vancouver Island: oceanographic and trophic interactions*. PhD thesis, University of British Columbia, 2002.

[49] S. Martell, A. Beattie, C. J. Walters, T. Nayar, and R. Briese. Simulating fisheries management strategies in the strait of georgia ecosystem using ecopath and ecosim. In T. J. Pitcher and K. Cochrane, editors, *Use of Ecosystem Models to Investigate Multispecies Management Strategies for Capture Fisheries*, number 10(2) in Fisheries Centre Research Reports, pages 16–23. 2002. URL https://dx.doi.org/10.14288/1.0348151.

[50] J. Martin. *The distribution, abundance and trophic ecology of the fishes of Darwin Harbour mangrove habitats*. PhD thesis, Charles Darwin University, Darwin, Australia, 2005.

[67] R. Olivieri, A. Cohen, and F. Chavez. An ecosystem model of monterey bay, california. In V. Christensen and D. Pauly, editors, *Trophic Models of Aquatic Ecosystems*, ICLARM Conference Proceedings, pages

315–322. ICLARM, Manila, 1993. URL https://hdl.handle.net/20.500.12348/2905.

[68] R. Olson and G. Watters. A model of the pelagic ecosystem in the eastern tropical Pacific ocean. *Inter-American Tropical Tuna Commission Bulletin*, 22:135–218, 2003. URL https://www.iattc.org/GetAttachment/e121271c-ffc6-4fbd-9451-b95b6cd5163b/Vol-22-No-3-2003-OLSON%2C-ROBERT-J-%2C-and-GEORGE-W-WATTERS_A-model-of-the-pelagic-ecosystem-in-the-eastern-tropical-Pacific-Ocean.pdf.

[69] S. Opitz. A quantitative model of the trophic interactions in a caribbean coral reef ecosystem. In V. Christensen and D. Pauly, editors, *Trophic Models of Aquatic Ecosystems*, ICLARM Conference Proceedings, pages 259–267. ICLARM, Manila, 1993. URL https://hdl.handle.net/20.500.12348/2905.

[70] H. Orek. An application of mass balance Ecopath model to the trophic structure in the Black Sea after anchovy collapse. M.s. thesis in marine science, Middle East Technical University, Turkey, 2000.

[77] P. Reyes-Marchant, J. Jamet, N. Lair, H. Taleb, and M. Palomares. A preliminary ecosystem model of a eutrophic lake (lake aydat, france). In V. Christensen and D. Pauly, editors, *Trophic Models of*

*Aquatic Ecosystems*, ICLARM Conference Proceedings, pages 95–102. ICLARM, Manila, 1993. URL https://hdl.handle.net/20.500.12348/2905.

[83] C. Savenkoff, H. Bourdages, D. Swain, S. Despatie, J. Hanson, R. Méthot, L. Morissette, and M. Hammill. Input data and parameter estimates for ecosystem models of the southern Gulf of St. Lawrence (mid-1980s and mid-1990s). Canadian Technical Report of Fisheries and Aquatic Sciences 2529, Fisheries and Oceans Canada, 2004. URL publications.gc.ca/pub?id=9.574112&sl=0.

[84] G. Silvestre, S. Selvanathan, and A. H. M. Salleh. Preliminary trophic model of the coastal fisheries resources of brunei darussalam, south china sea. In V. Christensen and D. Pauly, editors, *Trophic Models of Aquatic Ecosystems*, ICLARM Conference Proceedings, pages 300–306. ICLARM, Manila, 1993. URL https://hdl.handle.net/20.500.12348/2905.

[85] M. J. Smith, E. Sander, G. Barabás, and S. Allesina. Stability and feedback levels in food web models. *Ecol. Lett.*, 18:593–595, 2015. doi:10.1111/ele.12416.

[86] R. Stanford, K. Lunn, and S. Guénette. A preliminary, model of the atlantic coast of morocco for the mid-1980s. In S. Guenette, V. Christensen, and D. Pauly, editors, *Fisheries Impacts on North Atlantic Ecosystems: Models and Analyses*, number 9(4) in Fisheries Centre Research Reports, pages 314–344. 2001. URL https://dx.doi.org/10.14288/1.0348145.

[87] K. Stobberup, V. Ramos, and M. Coelho. Ecopath model of the cape verde coastal ecosystem. In M. L. D. Palomares and D. Pauly, editors, *West African Marine Ecosystems: Models and Fisheries Impacts*, number 12(7) in Fisheries Centre Research Reports, pages 39–56. 2004. URL https://dx.

doi.org/10.14288/1.0074805.

[98] M. J. Zetina-Rejón and F. Arreguín-Sánchez. Flujos de energía y estructura trófica de la sonda de campeche, suroeste del golfo de méxico. In A. T. Wakida Kusunoki, R. Solana-Sansores, and J. Uribe-Martinez, editors, *Memorias del III Foro de Camarón del Golfo de México y Mar Caribe*, pages 49–57.

Secretaría de Agricultura, Ganadería, Desarrollo Rural, Pesca y Alimentación; Instituto Nacional de la Pesca, 2003. URL https://www.imipas.gob.mx/portal/Publicaciones/memorias.php.
